# Polymeric immunoglobulin receptor (pIgR)-driven transcytosis clears target antigens from systemic circulation via a bispecific antibody

**DOI:** 10.64898/2026.12.01.769238

**Authors:** Jisu Chae, Suji Ha, Nara Shin, Jung Won Ahn, Jin Hwa Chung, Sang Ju Lee, Ebru Sezer, Hyori Kim, Seog-Young Kim, Junho Chung

## Abstract

Therapeutic antibodies frequently target soluble antigens, forming immune complexes that inhibit their binding to physiological receptors. These immune complexes persist in the circulation, leading to antigen stabilization, a dramatically increased half-life, and significant accumulation. To counteract the increased antigen burden, higher doses of therapeutic antibodies are often needed. Additionally, immune complexes frequently trigger inflammatory responses, inducing anti-drug antibodies (ADAs) and various adverse events.

In this study, we propose a novel antibody-based therapeutic strategy for soluble target antigens by facilitating their removal from systemic circulation via polymeric immunoglobulin receptor (pIgR)-mediated transcytosis through intestinal epithelial cells. This mechanism, which is naturally present for the transfer of IgA and IgM, was exploited using bispecific antibodies (bsAbs) designed to bind both pIgR and target antigens such as cotinine, a nicotine metabolite, and complement C5.

When administered to mice, bsAbs rapidly and completely cleared cotinine (400 nM peak concentration) and complement C5 (25 nM on average) from circulation. Notably, efficient depletion was achieved at low doses and exhibited dose-dependent durability. Furthermore, bsAb-mediated C5 removal demonstrated therapeutic efficacy comparable to that of a C5-neutralizing antibody in a dextran sulfate sodium (DSS)-induced colitis model in mice.

## Introduction

Currently, more than 25 therapeutic antibodies target soluble antigens, including cytokines, growth factors, complement proteins, viral proteins, and toxins, that persist in the circulation and contribute to pathological conditions (1). These antigen‒antibody immune complexes (ICs) may be cleared via phagocytosis. However, in many cases, they persist in circulation as small soluble forms, large lattices, or aggregates, depending on the nature of the target antigen, the antibody-to-antigen ratio, the antibody isotype, and other factors (2–4). These immune complexes interact with FcRn on vascular endothelial cells, which recycles them and significantly extends the half-life of antigens (5). Consequently, the dosage of therapeutic antibodies must be considerably higher than the amount of target antigens to counteract both newly synthesized antigens and those released from immune complexes. For example, the plasma concentration of VEGF (molecular weight: 21 kDa) ranges from 37 to 310 ng per liter in cancer patients and 27 to 30 ng per liter in healthy individuals (6). Given that the volume of extracellular fluid in a 70 kg human is 14 liters, the total amount of VEGF in a cancer patient is estimated to be 518 ng (24.7 pmol) to 4.3 μg (206.7 pmol) (7). In contrast, bevacizumab (molecular weight: 150 kDa) must be administered at 5 mg/kg every two weeks to achieve therapeutic efficacy, corresponding to a dose of 350 mg (2.33 μmol) for a 70 kg individual (https://www.avastin.com/hcp/dosing.html). This represents an approximately 11,000- to 94,000-fold molar excess relative to the estimated total VEGF burden. In addition, exogenous antibody ICs have been shown to be deposited in blood vessels and tissues. Once deposited, opsonization, complement activation, and leukocyte recruitment trigger proinflammatory responses in organs such as the liver, skin, and kidneys (2, 8, 9). Recently, a humanized monoclonal antibody against CCL20 was discontinued in clinical development due to severe vascular inflammation in multiple organs, with evidence of large IC deposits in tissues and, unexpectedly, high levels of aggregated monoclonal antibodies in the plasma complexed with complement proteins (4). Furthermore, the persistence of exogenous antibodies within ICs increases the likelihood of anti-drug antibody (ADA) development, potentially abolishing therapeutic effects (10).

Therefore, a therapeutic antibody with the potential to remove the target antigen from the systemic circulation would significantly reduce the chance of adverse events caused by ICs and ADA development. In addition, active removal of target antigens may reduce the antibody dose required to achieve therapeutic efficacy by preventing antigen accumulation, thereby potentially enabling subcutaneous administration.

One clinically important class of soluble targets consists of complement proteins, which are commonly inhibited using antibody-mediated neutralization strategies. Among these, complement C5 represents an attractive target for evaluating our approach because it serves as a central mediator of terminal complement activation through the generation of both C5a and the membrane attack complex (MAC) (11). Therapeutic inhibition of C5 has therefore emerged as an important strategy for the treatment of inflammatory and immune-mediated diseases. In preclinical studies, multiple surrogate anti-mouse C5 antibodies, including BB5.1 and 4G2, have demonstrated efficacy across diverse disease models, including collagen antibody-induced arthritis, ischemia-reperfusion injury, atherosclerosis, epidermolysis bullosa acquisita, myasthenia gravis, and colitis (11–20). However, these studies generally relied on repeated administration of relatively high antibody doses, often ranging from 20–50 mg/kg, to maintain sustained complement suppression. Although these approaches effectively neutralize C5 activity, they do not actively eliminate the target molecule itself.

In this study, we developed bispecific antibodies (bsAbs) that target both the polymeric immunoglobulin receptor (pIgR) and specific antigens in circulation and evaluated whether these bsAbs could actively remove target antigens. pIgR is a membrane protein highly expressed on the basolateral surface of the intestinal mucosal epithelium (21, 22). It transports polymeric immunoglobulins from the lamina propria into organ cavities to provide immune protection against pathogens (23). This process occurs via transcytosis, in which polymeric immunoglobulins bind to the ectodomain of pIgR on the basolateral side of the epithelium, undergo endocytosis, traverse the cell within endosomes, and are released at the apical side without undergoing lysosomal degradation (21, 24).

To validate this approach, we designed a bsAb targeting both cotinine and pIgR and examined whether it could facilitate the removal of cotinine from systemic circulation. Cotinine was chosen as a model target because of its absence in human and mouse biological systems, inert nature, and nontoxic properties (25). We next demonstrated that complement C5 in the blood could be efficiently removed from systemic circulation by a bsAb targeting both complement C5 and pIgR. Dose–response analysis further showed that depletion of circulating complement C5 could be achieved at low doses in vivo, supporting both the high therapeutic potency of this approach and its feasibility for subcutaneous administration. This bsAb also provided protection against dextran sulfate sodium (DSS)-induced colitis comparable to that of a conventional complement C5-neutralizing antibody.

On the basis of these findings, we propose that a bispecific antibody binding both pIgR and the antigen can actively remove the target from systemic circulation, providing an effective means to regulate its function without IC accumulation. This approach not only mitigates IC-related adverse effects but also has the potential to reduce antibody dosage requirements, thereby enabling subcutaneous delivery as a more practical and patient-friendly therapeutic option.

## Results

### Preparation of an anti-pIgR × cotinine tetravalent bispecific antibody (anti-pIgR × cotinine bsAb)

We constructed a chicken immune antibody phage display library and selected an antibody clone, 1-1E, which reacts to both human and mouse pIgR from biopanning, as previously described (26). The antibodies were bound to human and mouse pIgR, with K_D_ constants of <10⁻¹² M and 1.05 × 10⁻⁹ M, respectively, as determined by biolayer interferometry (Octet system), as described in the Supplementary Methods (Supplementary Figure 1). The anti-pIgR antibody was then used to generate a tetravalent bispecific anti-pIgR × cotinine antibody (anti-pIgR × cotinine bsAb) (Fig. 1a). The bispecific antibody has a human IgG_1_ backbone, with F_ab_ domains containing anti-pIgR variable heavy and light chains, and an anti-cotinine scFv (V_H_–(G₄S)₃–V_L_) fused to the CH_3_ C-terminus via a flexible (G₄S)₃ linker.

**Fig 1.**
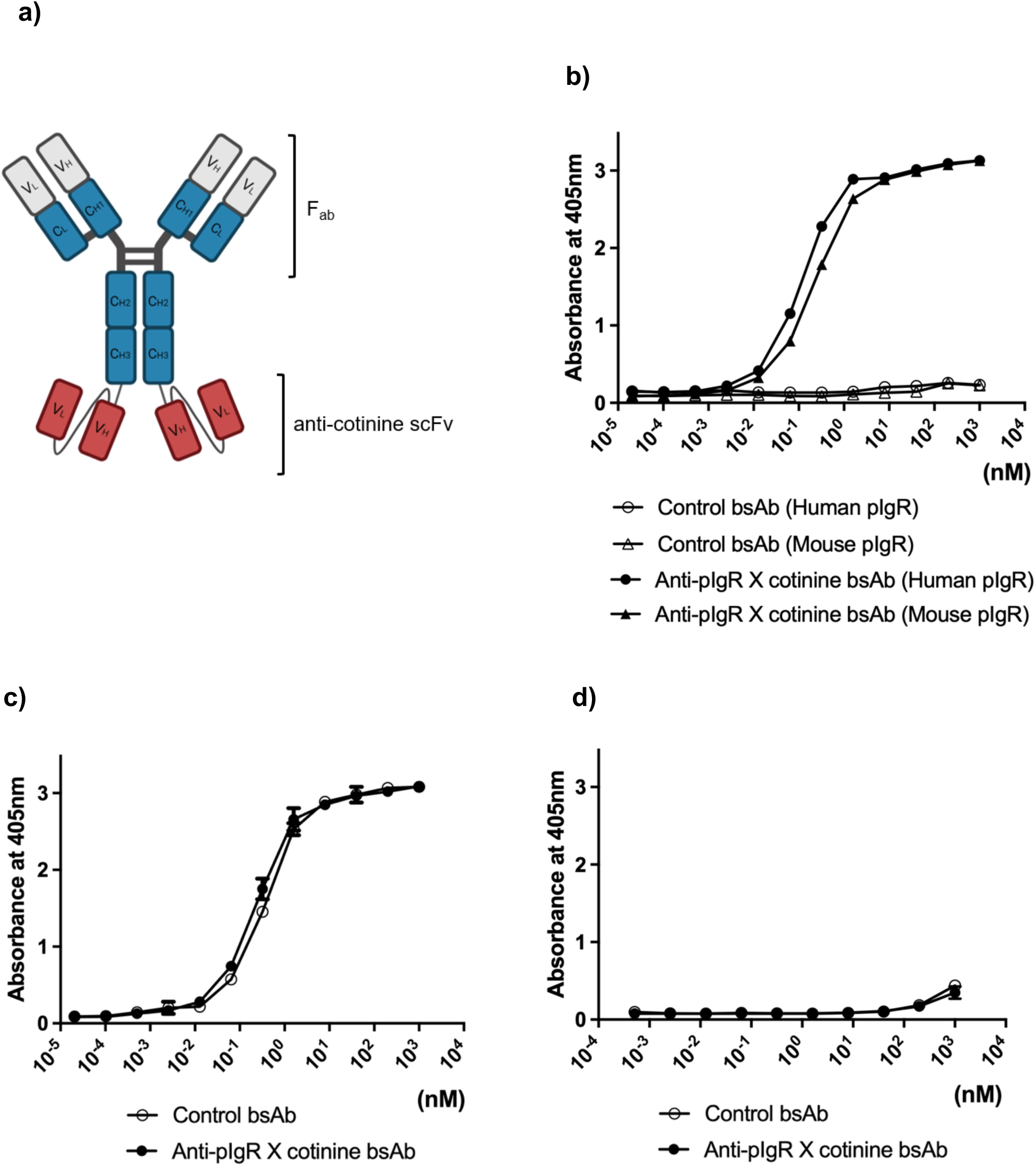
Structure and characterization of bispecific antibodies (bsAb). (a) The tetravalent bispecific antibody comprises two anti-cotinine single-chain variable fragments (scFv) fused to the C_H3_ domains of human IgG_1_ targeting pIgR or EGFR (control bsAb).. (b - d) The microtiter plate wells were coated with human and mouse pIgR (b) or cotinine-BSA (c) and blocked with bovine serum albumin (BSA). To check background binding, another plate was only blocked with BSA (d). Anti-pIgR × cotinine bsAb or anti-EGFR × cotinine bsAb (control bsAb) was added to each well and bound antibodies were detected using horseradish peroxidase (HRP)-conjugated anti-human IgG (Fc-specific) antibody and ABTS substrate solution. Absorbance was measured at 405 nm. Data are shown as mean ± SD from duplicate experiments.

The anti-cotinine monoclonal antibody, with a K_D_ constant of 4.9 × 10⁻¹² M, was previously developed by our group (27). As a control, we generated an anti-human EGFR × cotinine bispecific antibody with the V_H_ and V_L_ sequences of cetuximab (control bsAb) (28) (Supplementary Figure 2a). Cetuximab is known not to bind mouse EGFR (29). Both antibodies were produced in a eukaryotic expression system and purified as previously described. (28).

In enzyme-linked immunosorbent assays (ELISAs), the anti-pIgR × cotinine bsAb had EC_50_ values of 0.12 nM, 0.23 nM, and 0.24 nM for human pIgR, mouse pIgR, and cotinine-conjugated BSA, respectively (Fig. 1b,c). The binding of the anti-pIgR × cotinine bsAb to the recombinant pIgR was stronger than that of dimeric IgA, the natural ligand of pIgR (K_D_ constant = 55 nM) (30). In contrast, the control bsAb bound cotinine-conjugated BSA with similar affinity but showed no detectable binding to either human or mouse pIgR. Both bsAbs exhibited negligible background signals (Fig. 1d).

ELISA and flow cytometry were used to assess the ability of the anti-pIgR × cotinine bispecific antibody to bind pIgR and cotinine simultaneously. For ELISA, recombinant human pIgR-coated microtiter plates were incubated with the bsAb, followed by the addition of bivalent cotinine-conjugated peptide crosslinked with biotin (C-B-C) (molecular weight: 1.55 kDa) (Fig. 2a), as previously described (28). Horseradish peroxidase (HRP)-conjugated streptavidin was then added to detect the bound bsAb. These results confirmed that the bsAb could simultaneously bind both pIgR and cotinine (Fig. 2b). Using flow cytometry, we tested whether the bsAb could bind cotinine and membrane-bound pIgR concurrently. To this end, we generated MDCK cells expressing human pIgR (MDCK-hpIgR) using lentiviral transduction (Supplementary Figure 3). These cells were treated with an anti-pIgR × cotinine bsAb preincubated with C-B-C, followed by staining with APC-conjugated streptavidin and a FITC-conjugated anti-human Fc antibody. Flow cytometry analysis confirmed that the bsAb successfully bound both membrane-bound pIgR and cotinine simultaneously (Fig. 2c).

**Fig 2.**
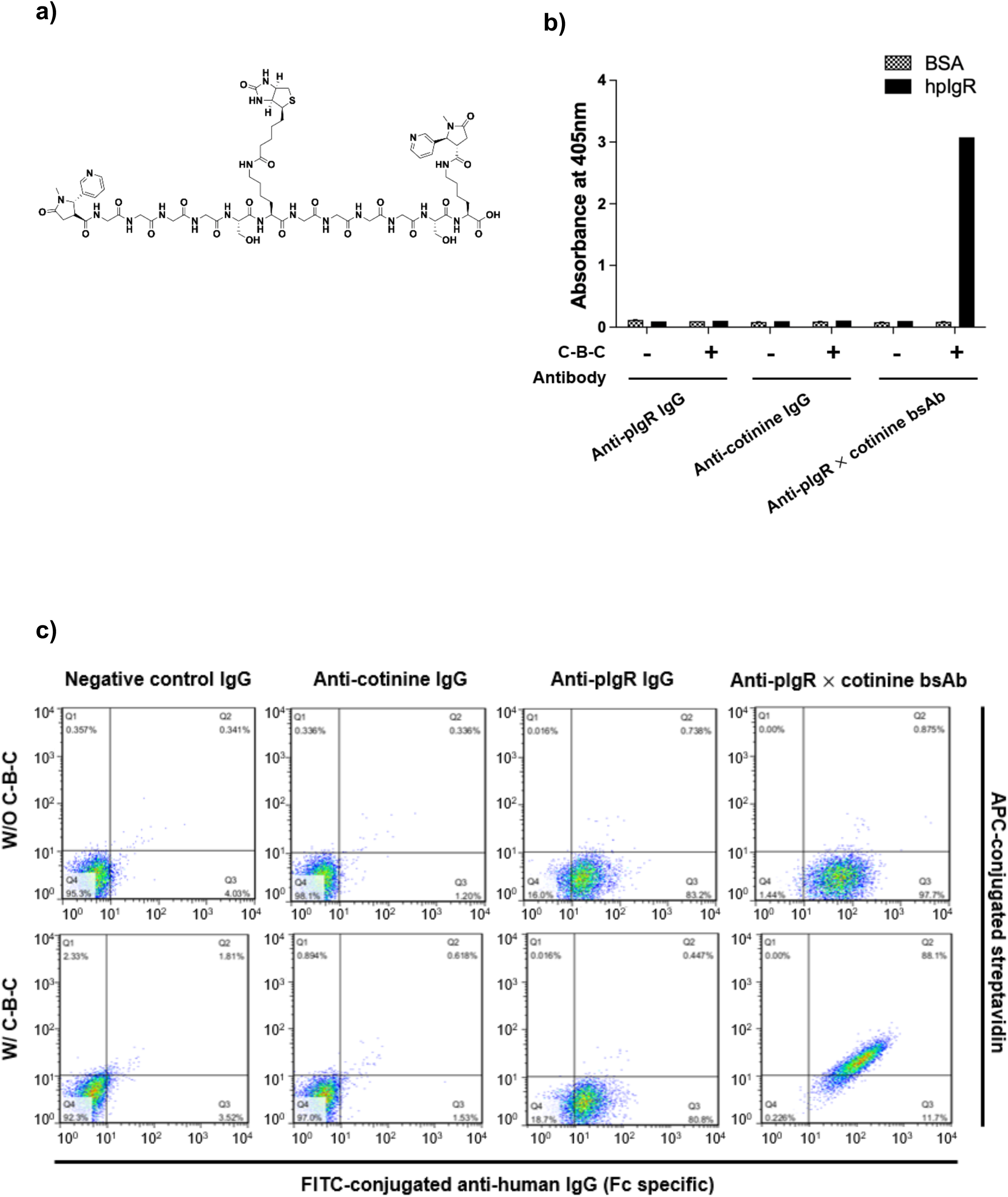
Bispecific binding of anti-pIgR × cotinine bispecific antibody (bsAb) to cotinine-biotin-cotinine (C-B-C) and recombinant or membrane-expressed polymeric immunoglobulin receptor (pIgR). (a) Chemical structure of bivalent cotinine-conjugated peptide crosslinked with biotin, termed cotinine-biotin-cotinine (C-B-C). (b) Anti-pIgR IgG, anti-cotinine IgG, and anti-pIgR × cotinine bsAb were added to microtiter plate wells coated with either recombinant human pIgR or bovine serum albumin (BSA), followed by the addition of C-B-C. Wells were probed with horseradish peroxidase (HRP)-conjugated streptavidin, followed by the addition of ABTS substrate solution. Absorbance was measured at 405 nm. (c) MDCK cells stably expressing human pIgR (MDCK-hpIgR) were incubated with control IgG (palivizumab), anti-cotinine IgG, anti-pIgR IgG and anti-pIgR × cotinine bsAb in the presence (W) or absence (W/O) of C-B-C. Cells were stained with fluorescein isothiocyanate (FITC)-conjugated anti-human IgG (Fc-specific) and APC-conjugated streptavidin for flow cytometry analysis.

### The anti-pIgR × cotinine bsAb mediates the transcytosis of cotinine across a monolayer of human pIgR-expressing cells

The ability of the anti-pIgR × cotinine bsAb to mediate the transcytosis of C–B–C across an MDCK-hpIgR cell monolayer was evaluated. MDCK-hpIgR or parental MDCK cells were seeded on permeable supports to form polarized monolayers, and the transcytosis of the C–B–C/bsAb complex was assessed. Prior to the experiment, the formation of tight junctions in both MDCK and MDCK-hpIgR cell monolayers was confirmed using a luciferase assay as described previously (31) (Supplementary Figure 4). After confirming monolayer integrity, the anti-pIgR × cotinine bsAb and C-B-C were added to the basolateral chamber. At 12 and 24 hours, the apical chamber media were collected, and the concentration of the C-B-C/bsAb complex was measured (Fig. 3, Supplementary Figure 5). At both time points, the amount of transcytosed C-B-C/anti-pIgR × cotinine bsAb complex was significantly greater than that of the C-B-C/control bsAb complex transcytosed through the MDCK-hpIgR cell monolayer. This difference was not observed in experiments using wild-type MDCK cells. These findings demonstrate that the pIgR-targeting bsAb can capture its target antigen and mediate pIgR-dependent transcytosis through pIgR-expressing cells.

**Fig 3.**
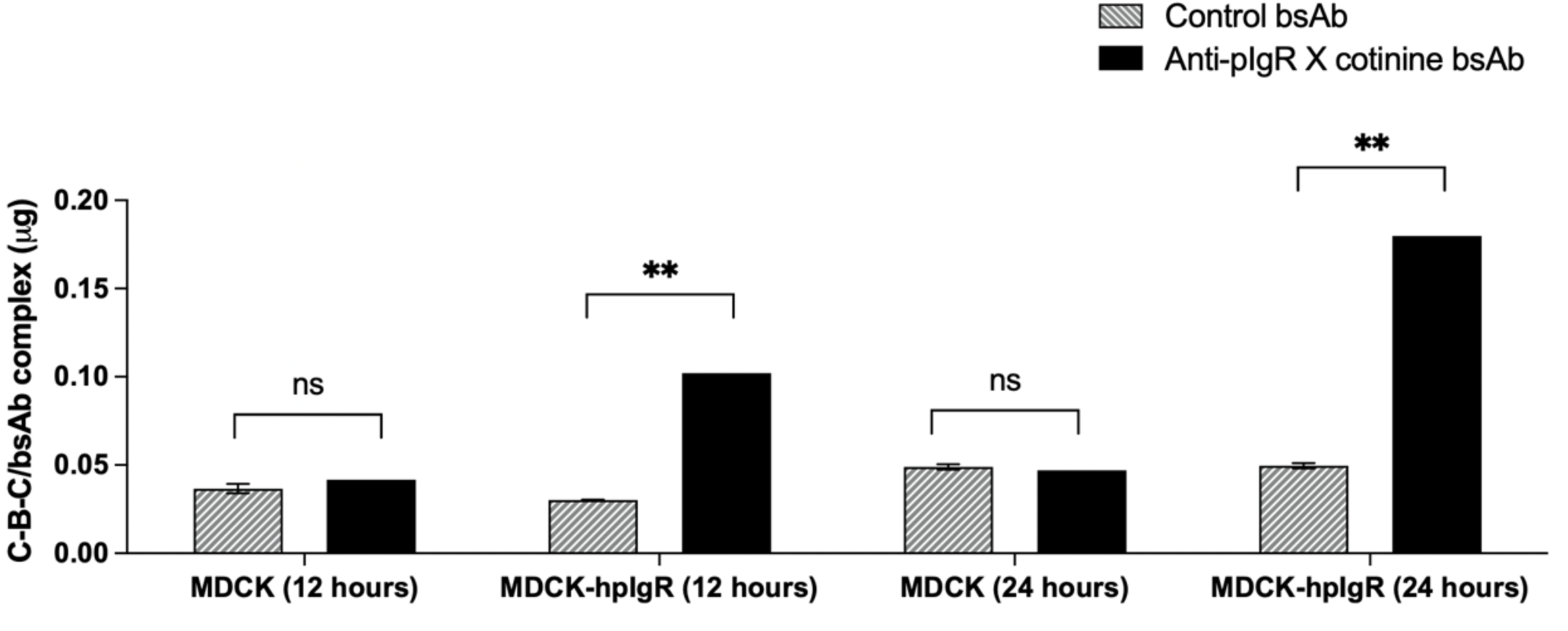
*In vitro* transcytosis assay using MDCK cell monolayers. BsAb was added to the basolateral chamber of wild-type MDCK or MDCK-hpIgR cell monolayers in medium containing C-B-C and bsAb at an equimolar ratio. After 12 and 24 hours, apical medium was collected, and C-B-C/bsAb complexes were quantified by ELISA. Microtiter plates were coated with streptavidin, blocked, treated with the apical medium, washed, and probed with HRP-conjugated goat anti-human kappa-light chain antibody. After adding ABTS substrate solution, the absorbance was measured at 405 nm. Data are shown as mean ± SD from duplicate experiments. **p<0.01

### The anti-pIgR × cotinine bsAb mediates the transport of C-B-C from the bloodstream into the intestinal lumen

We then tested whether the anti-pIgR × cotinine bsAb actively removed C-B-C from the systemic circulation *in vivo*. C57BL/6 mice were injected with anti-pIgR × cotinine bsAb or control bsAb, both of which were complexed with C-B-C at an equimolar ratio. The mice were then sacrificed at 0.5, 1, 3, and 6 hours post-injection (n = 3 per group). Blood samples were collected at these time points to quantify the plasma concentration of the C-B-C/bsAb complex using ELISA (Supplementary Figure 6). The average plasma concentration of the C-B-C/anti-pIgR × cotinine bsAb complex declined sharply from 75 μg/ml at 0.5 hours to 10 μg/ml at 6 hours (Fig. 4a, Supplementary Figure 6a). This sharp reduction was not observed in the control bsAb group. At all monitored time points, the concentration of the C-B-C/anti-pIgR × cotinine bsAb complex was significantly lower than that of the C-B-C/control bsAb complex (Fig. 4a).

**Fig 4.**
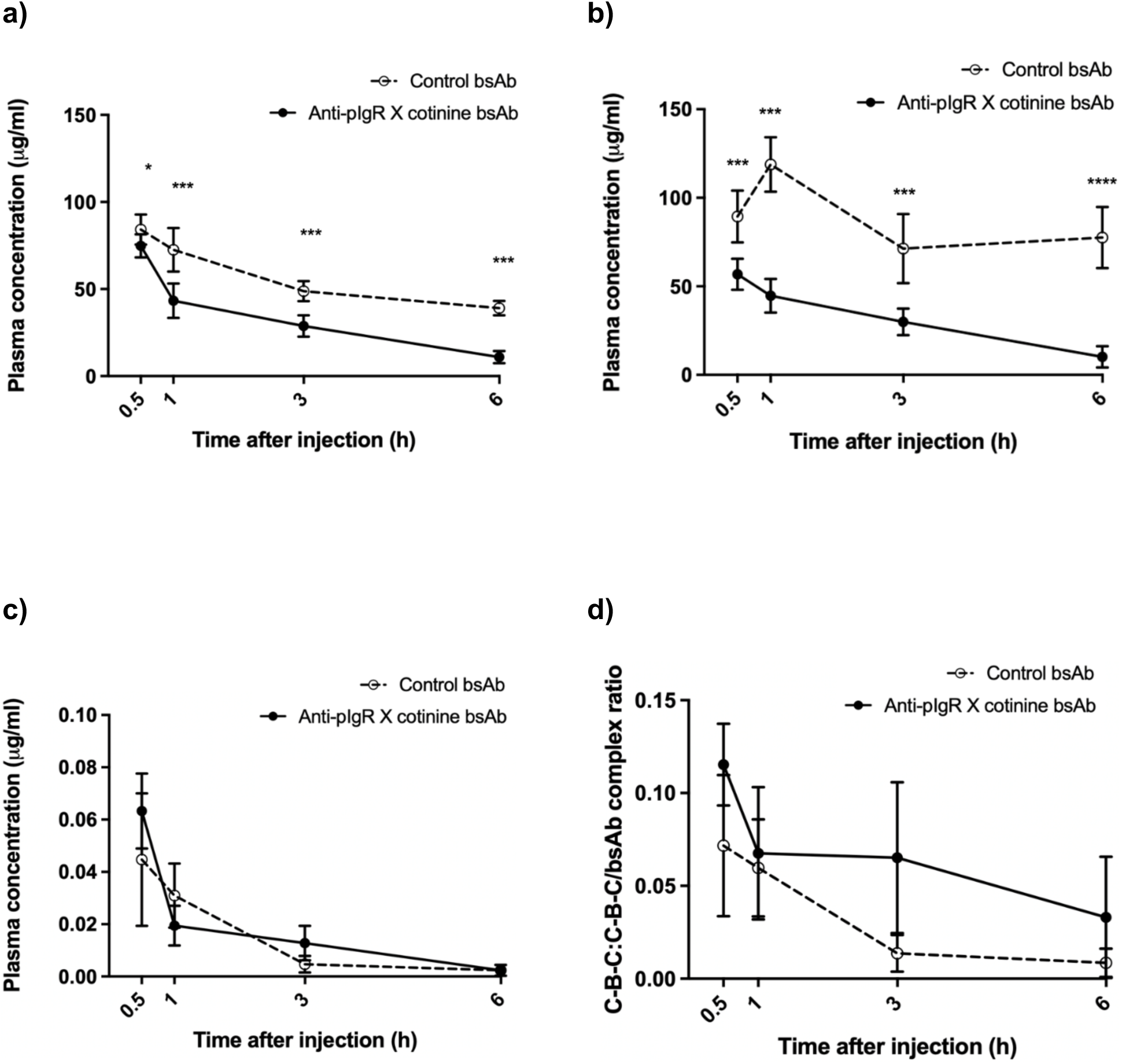
Clearance of C-B-C/bsAb complex from systemic circulation. C57BL/6 mice were injected with C-B-C/bsAb complex. Blood samples were collected at 0.5, 1, 3, and 6 hours (n = 3/group). (a-c) Plasma concentrations of C-B-C/bsAb complex (a), bsAb (b), and free C-B-C (c) were measured by ELISA. Microtiter plates were coated and probed as follows: streptavidin and HRP-conjugated goat anti-human kappa light chain antibody (a); goat anti-human IgG (Fc-specific) antibody followed by goat anti-human kappa light chain antibody (b); and anti-cotinine scFv-hFc recombinant fusion protein followed by HRP-conjugated streptavidin (c). ABTS substrate solution was added, and absorbance was measured at 405 nm. Concentrations were determined using standard curves. d) The molar ratio of free C-B-C to C-B-C/bsAb complex in plasma was calculated at each time point. The results are shown as the mean ± SD acquired from experiments conducted in triplicate. ***p<0.001, ****p<0.00001

A separate ELISA confirmed that the anti-pIgR × cotinine bsAb was cleared more rapidly from the systemic circulation than the control bsAb was. Its plasma concentration remained significantly lower than that of the control bsAb at all monitored time points (Fig. 4b, Supplementary Figure 6b). We also measured the plasma concentration of free C-B-C (not complexed with the bsAb) (Fig. 4c, Supplementary Figure 6c) and calculated the average molar ratio of free C-B-C to complexed C-B-C.

At 0.5 hours, the ratio was 0.11 for the C-B-C/anti-pIgR × cotinine bsAb complex and 0.07 for the C-B-C/control bsAb complex. This ratio progressively decreased over time (Fig. 4d). However, no statistically significant differences in free C–B–C levels or ratios were observed between mice injected with the C–B–C/anti-pIgR × cotinine bsAb complex and those injected with the C–B–C/control bsAb complex. These findings suggest that the more rapid decline in the plasma concentration of the C–B–C/anti-pIgR × cotinine bsAb complex, compared with that of the C-B-C/control bsAb complex, was primarily due to the clearance of the intact complex from circulation rather than preferential dissociation of C–B–C from the C–B–C/anti-pIgR × cotinine bsAb complex followed by renal elimination.

We analyzed the biodistribution of the anti-pIgR × cotinine bsAb and control bsAb after labeling them with ⁸⁹Zr, as described in the Supplementary Methods (Supplementary Figure 7). After radiolabeled antibodies with an activity of 7.4 MBq were incubated with C-B-C, the complexes were injected into the mice (n = 6 per group). Twelve major organ and blood samples were collected at 0.5, 1, 3, and 6 hours post-injection. To quantify the tissue distribution of the radiolabeled bsAbs, we first measured radioactivity in excised, weight-determined portions of each organ or in blood samples. The total activity for each organ was then extrapolated by multiplying the measured radioactivity by the total mass of the corresponding organ. This value was then normalized to the total injected radioactivity to calculate the percentage of injected dose (%ID) for each organ. At all time points, the majority of both bsAbs were localized to the liver, which is consistent with the typical biodistribution of IgG (Supplementary Figure 7a-d) (32). The liver localization of the ⁸⁹Zr-labeled anti-pIgR × cotinine bsAb was slightly lower than that of the ⁸⁹Zr-labeled control bsAb at all the observed time points except at 1 hour, although these differences were not statistically significant. Six hours post-injection, the %ID values for the ⁸⁹Zr-labeled anti-pIgR × cotinine bsAb and ⁸⁹Zr-labeled control bsAb in the liver were 51.5% and 66.0%, respectively (Supplementary Figure 7d). PET imaging was used to assess liver-associated radioactivity at 1 hour, 2 days, and 6 days post-injection. (Supplementary Figure 7e). A slightly greater accumulation of the ⁹Zr-labeled anti-pIgR × cotinine bsAb than the ⁸⁹Zr-labeled control bsAb in the liver was observed at 1 hour (35.6% and 30.2%, respectively) and 2 days (16.8% and 19.4%, respectively); however, by day 6, the difference was no longer significant (15.9% and 17.9%, respectively). As no significant or unexpected off-target tissue localization was observed in either experiment, we concluded that the decline in the circulating C-B-C/anti-pIgR × cotinine bsAb complex is attributable to pIgR-mediated transcytosis rather than nonspecific tissue accumulation.

To determine whether the removal of C-B-C by the anti-pIgR × cotinine bsAb occurred via intestinal epithelial transcytosis, we quantified the amount of C-B-C transcytosed into the intestinal lumen. For this purpose, feces were collected from the small and large intestines of mice sacrificed at 0.5, 1, 3, and 6 hours post-injection. The fecal samples were lyophilized, weighed, and suspended in PBS. The suspensions were then incubated at room temperature for 2 hours with periodic vortexing to dissolve soluble materials. After centrifugation, the supernatant was heated to 90°C for 10 minutes, followed by a second centrifugation. This process facilitated the release of C-B-C from C-B-C/bsAb complexes and other macromolecular debris present in the feces. The resulting supernatant was subjected to ELISA to quantify the C-B-C present in fecal samples from both the small and large intestines. We confirmed that C-B-C in C-B-C/bsAb complexes was effectively released using this protocol (Supplementary Figure 8).

The amount of C-B-C in both the small and large intestines of mice injected with the C-B-C/anti-pIgR × cotinine bsAb complex was significantly greater than that of mice injected with the C–B–C/control bsAb complex at all time points except 1 hour in the large intestine. The amount gradually increased over time in the mice injected with the anti-pIgR × cotinine bsAb/cotinine complex from 0.5 - 6 hours (Fig. 5a,b). When data from the small and large intestines were combined, the total accumulated amount of C-B-C in the fecal samples of the mice injected with the anti-pIgR × cotinine bsAb/cotinine complex accounted for 13.3% of the injected dose, which was significantly greater than that observed in the samples of mice injected with the control bsAb/cotinine complex (0.75%). On the basis of these observations, we concluded that the anti-pIgR × cotinine bsAb effectively facilitates the removal of C-B-C from systemic circulation via pIgR-mediated transcytosis through intestinal epithelial cells.

**Fig 5.**
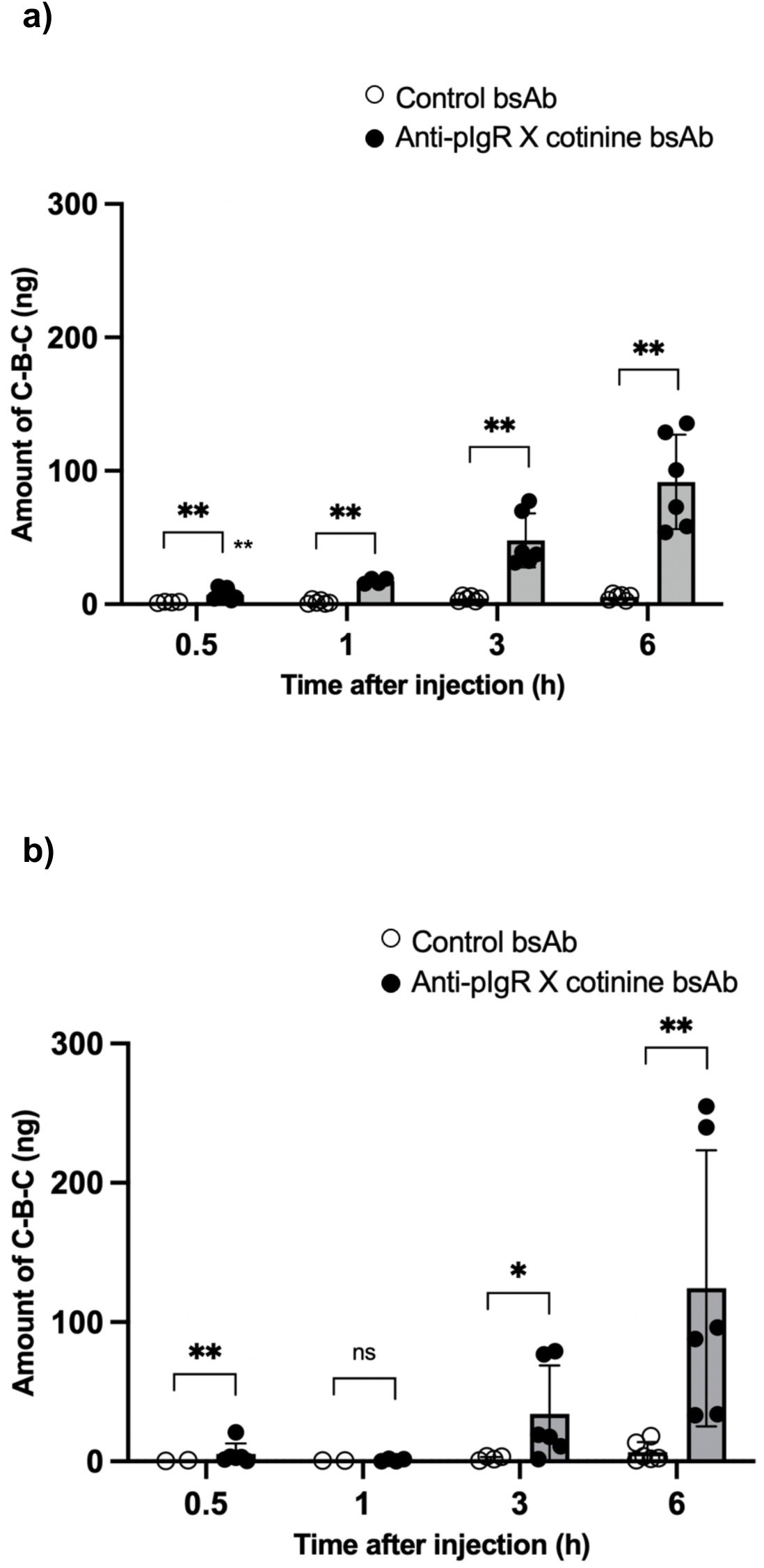
Accumulation of C-B-C in feces. C57BL/6 mice were injected with C-B-C/bsAb complex, and their feces were collected after 0.5, 1, 3 and 6 hours from the small intestine (a) and large intestine (b) (n = 3/group). The C-B-C in the fecal samples was quantified by ELISA. The wells of microtiter plates were coated with anti-cotinine scFv-hFc recombinant fusion protein and probed with HRP-conjugated streptavidin. ABTS substrate solution was added to the wells and absorbance was measured at 405 nm. Concentrations were determined using standard curves. The results are shown as the mean ± SD acquired from experiments conducted in duplicates. *p < 0.05, **p < 0.01

### Anti-pIgR × complement C5 bsAb eliminates complement C5 from systemic circulation and alleviates dextran sulfate sodium (DSS)-induced colitis in mice

The activation of the complement system plays a critical role in inflammation, and inhibition of complement C5 activation can prevent the final common pathway of complement-dependent cytotoxicity (33). In mice, dextran sulfate sodium (DSS) induces colitis resembling inflammatory bowel disease (IBD) in humans, and inhibition of complement C5 activation has been shown to reduce disease severity (12, 34, 35). Here, we investigated whether an anti-pIgR × complement C5 bsAb could eliminate circulating complement C5 and attenuate DSS-induced colitis.

We previously developed an anti-complement C5 antibody capable of inhibiting mouse complement C5 activation (36). The variable regions of this antibody were used to generate the anti-pIgR × complement C5 bsAb in the same tetravalent format as the anti-pIgR × cotinine bsAb. In parallel, an anti-complement C5 IgG control antibody was produced in a eukaryotic expression system. The purity of both antibodies was confirmed by SDS–PAGE (Supplementary Figure 9a) and their binding properties were validated by ELISA (Supplementary Figure 9b,c).

The mice were injected with anti-pIgR × complement C5 bsAb, anti-complement C5 IgG, or vehicle (n = 3 per group). Blood samples were collected at 0.5, 2, 6, 24, 48, 72, 120, and 168 hours post-injection to determine the plasma complement C5 concentration using ELISA. We previously confirmed that the injected anti-complement C5 antibodies do not interfere with the ELISA in determining the concentration of complement C5 (Supplementary Figure 10). The anti-pIgR × complement C5 bsAb induced rapid depletion of circulating C5, which became undetectable by 6 hours and remained suppressed through 24 hours (Fig. 6a). C5 levels began to recover at 48 hours and gradually increased thereafter but remained significantly lower than those in mice treated with anti-complement C5 IgG at 168 hours (Fig. 6a). While the turnover rate of complement C5 in mice has not been reported, these observations align with the reported 60-hour turnover rate in humans (34). These results demonstrate that anti-pIgR × complement C5 bsAb efficiently removes complement C5, a molecule with a relatively high plasma concentration in mice (25 nM) and large molecular weight (190 kDa) (37), with sustained depletion observed throughout the study period.

**Fig. 6.**
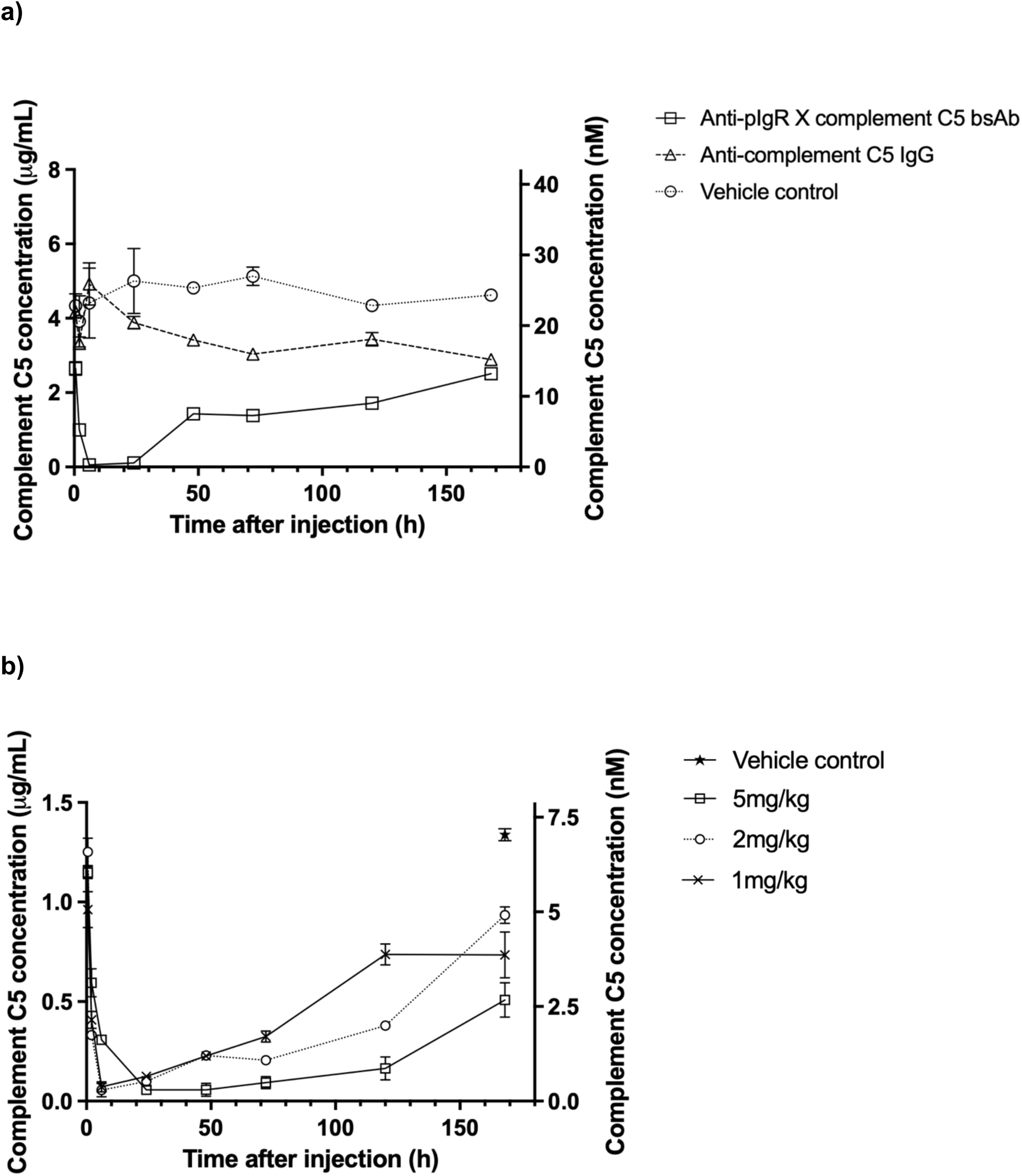
Kinetics and dose dependency of anti-pIgR × complement C5 bsAb-mediated plasma complement C5 elimination. **(a)** C57BL/6 mice were injected with anti-pIgR × complement C5 bsAb, anti-complement C5 IgG, or vehicle (PBS) at 10 mg/kg. Mice were sacrificed at 0.5, 2, 6, 24, 48, 72, 120, and 168 h post-injection, and blood samples were collected (n = 3/group). Plasma complement C5 levels were measured by ELISA, and concentrations were determined using standard curves. Data represent mean ± SD from duplicate experiments. Asterisks indicate statistical differences between anti-complement C5 IgG and anti-pIgR × complement C5 bsAb groups (**p < 0.01). **(b)** To assess dose dependency, C57BL/6 mice were injected with anti-pIgR × complement C5 bsAb at 1, 2, or 5 mg/kg. Mice were sacrificed at 0.5, 2, 6, 24, 48, 72, 120, and 168 h post-injection, and blood samples were collected (n = 3/group). Plasma complement C5 levels were measured by ELISA, and concentrations were determined using standard curves. Data represent mean ± SD.

To evaluate the effect of lower doses on systemic C5 depletion, mice were administered 1, 2, or 5 mg/kg of anti-pIgR × C5 bsAb (n = 3 per group) (Fig. 6b). Administration of 1 or 2 mg/kg resulted in rapid depletion of circulating C5, with approximately 5% of baseline remaining at 6 hours, corresponding to plasma concentrations of 0.07 and 0.06 μg/mL, respectively. C5 levels remained below 10% at 24 hours and gradually increased thereafter. In contrast, injection at 5 mg/kg achieved a similar extent of depletion by 24 hours but maintained suppression, with C5 levels remaining at approximately 7% of baseline (0.09 μg/mL) through 72 hours and increasing only modestly to approximately 12% of baseline (0.16 μg/mL) by 120 hours. At the final time point (168 hours), plasma C5 concentrations had recovered to 54.9%, 70.0%, and 38.0% of baseline in mice treated with 1, 2, and 5 mg/kg, respectively. Notably, C5 levels remained below baseline across all dose groups, indicating sustained depletion. Together, these data indicate that reduced doses of anti-pIgR × C5 bsAb retained substantial C5-depleting activity, although the lower baseline C5 concentrations in this cohort limit direct comparison with the initial 10 mg/kg study.

To evaluate therapeutic efficacy under conditions of maximal target suppression, mice were treated with anti-pIgR × complement C5 bsAb (10 mg/kg), anti-complement C5 IgG (10 mg/kg), or vehicle (PBS) on day 0, followed by DSS administration in drinking water for 7 days (n = 12 per group). A second dose was administered on day 2. On day 7, the mice were weighed and sacrificed, and blood and intestinal samples were collected. The disease activity index (DAI) was used to evaluate colitis severity, following a previously established protocol (38). Disease activity index (DAI) scores were significantly reduced in the anti-pIgR × complement C5 bsAb group compared with vehicle controls and were comparable to, or slightly lower than, those observed in the anti-complement C5 IgG group, although the difference was not statistically significant (Fig. 7a).

**Fig 7.**
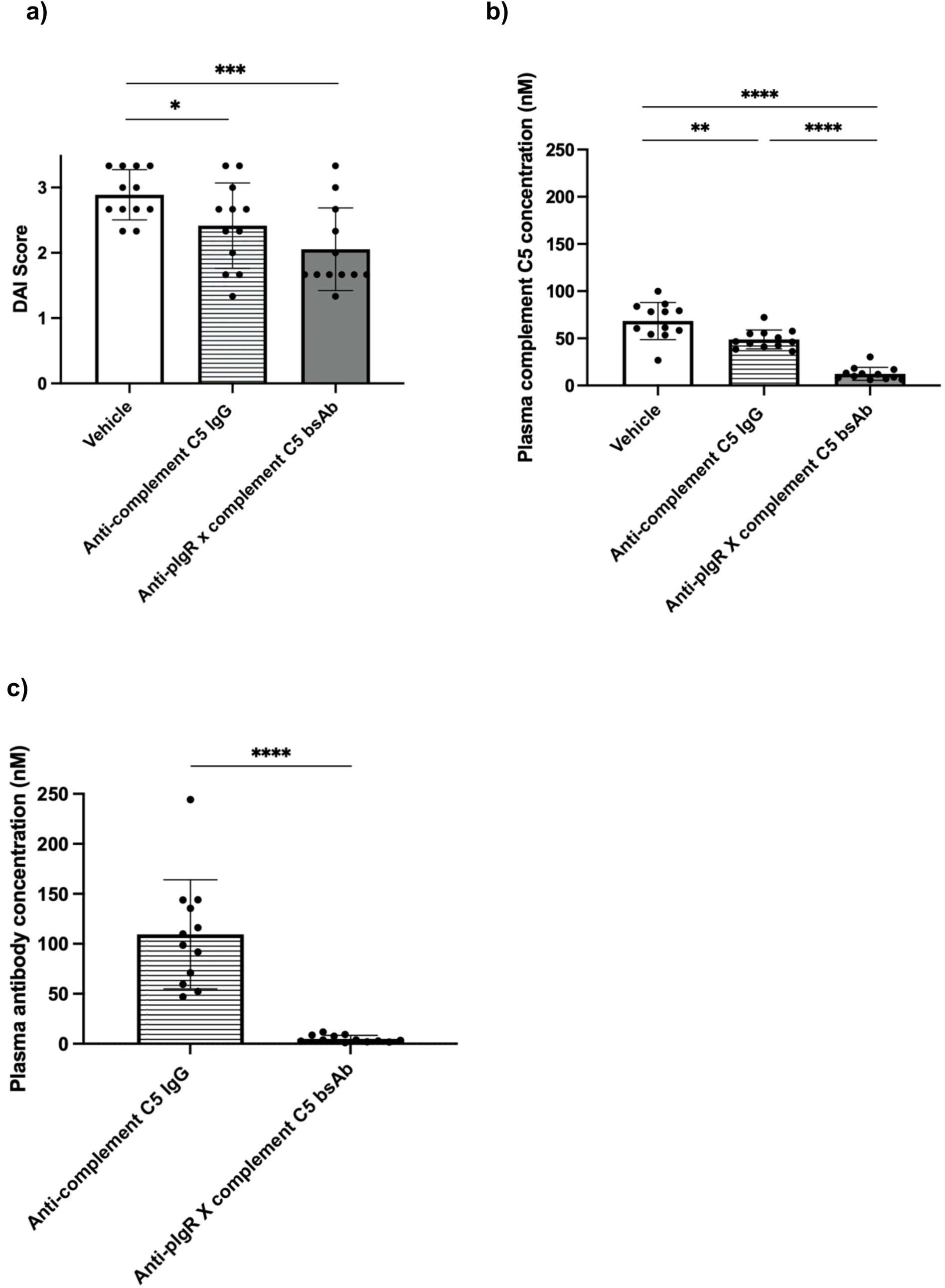
Effect of anti-pIgR × complement C5 bsAb on DSS-induced colitis. C57BL/6 mice were injected intravenously with anti-complement C5 IgG, anti-pIgR × complement C5 bsAb or vehicle (PBS) at 10 mg/kg on day 0 and 48 hours after the initial administration of 2.5 % dextran sulfate sodium (DSS). (a) Disease activity index (DAI) scores were assessed on Day 7. (b) Plasma concentration of complement C5 on Day 7 was measured by ELISA (c) The plasma concentration of bsAb or IgG antibody in the plasma on Day 7 was measured by ELISA. Data represent means ± SD (n = 12 per group). *p<0.05, *p<0.01, ***p<0.001, ****p<0.0001

Consistent with these findings, plasma complement C5 concentrations were markedly reduced in bsAb-treated mice (2.3 μg/mL, 12.1 nM) compared with vehicle (12.9 μg/mL, 67.9 nM) and anti-complement C5 IgG (9.3 μg/mL, 49.0 nM) groups (Fig. 7b). Notably, the plasma concentration of the bsAb (1.0 μg/mL, 4.8 nM) was substantially lower than that of the anti-complement C5 IgG (16.4 μg/mL, 109.5 nM) (Fig. 7c). Together, these results indicate that anti-pIgR × complement C5 bsAb achieves potent systemic depletion of complement C5 and provides therapeutic efficacy comparable to that of a conventional C5-neutralizing antibody in DSS-induced colitis.

## Discussion

The pIgR is a highly glycosylated type I transmembrane protein with a molecular weight of approximately 120 kDa. Its extracellular, transmembrane, and cytoplasmic domains consist of 620, 23, and 103 amino acids, respectively (21). pIgR is predominantly expressed by epithelial cells lining the gastrointestinal and glandular mucosa (39). Mucosal epithelial cells are polarized, with the basolateral surface facing the lamina propria, which contains IgA and IgM, while the apical surface faces the lumen. This polarity is critical for directional transport across the epithelial barrier, with the predominant direction being from the basolateral to the apical side (40). Numerous studies using Madin‒Darby canine kidney (MDCK) cell systems have shown that newly synthesized pIgR is preferentially targeted to the basolateral surface, a process mediated by a basolateral sorting signal within the cytoplasmic domain (41).

pIgR primarily binds to dimeric IgA (dIgA) and pentameric IgM (42). While IgA is mostly monomeric in serum, mucosal plasma cells produce it predominantly as dIgA, in which two monomers are linked by disulfide bonds with the J chain. IgM rarely exists as a monomer and typically forms pentamers or hexamers, with or without a J chain (43). The pentameric form of IgM, which binds to pIgR, consists of five IgM monomers and a J chain. The extracellular portion of pIgR comprises six domains, with domains 1–5 resembling immunoglobulin-like domains, each stabilized by disulfide bonds containing conserved cysteine residues across species (21). Domain 6, located near the membrane, is highly variable among species and contains a proteolytic cleavage site.

In the absence of dIgA or pentameric IgM, pIgR adopts a closed conformation, with domain 1 positioned between domains 2 and 5 (40). Upon ligand binding, hydrophilic residues of pIgR interact with the J chain and the heavy chains of dIgA or pentameric IgM, triggering a conformational shift to an open state, which facilitates transcytosis. To cross the epithelial layer, dIgA binds to pIgR, forming the dIgA-pIgR complex. This complex is internalized into basolateral early endosomes (BEEs), followed by trafficking through common endosomes (CEs). Within the CE, the complex segregates from other internalized molecules and moves to apical recycling endosomes (AREs), located beneath the apical membrane. The complex is presented on the apical surface and cleaved, producing the secretory component (SC), which remains associated with dIgA. This SC-dIgA complex is then released into the lumen. The SC, consisting of domains 1–5 of pIgR, serves to stabilize and protect immunoglobulins from proteolytic degradation (21).

The ability of pIgR to transport molecules via transcytosis was initially demonstrated *in vitro*. Early experiments revealed that F_ab_ fragments of guinea pig antibodies against rabbit SC were successfully transported across MDCK cells transfected with rabbit pIgR (44). Other studies further demonstrated the transcytosis capability of pIgR. A fusion protein comprising anti-human pIgR scFv linked to α1-antitrypsin (A1AT) was transported through pIgR-expressing MDCK cells, where it formed inactivation complexes with neutrophil elastase, highlighting its potential application in cystic fibrosis treatment (45). Two mouse monoclonal antibodies with strong binding affinity for SC and secretory IgA exhibit rapid unidirectional transcytosis through pIgR-transfected MDCK cells and the human bronchial cell line 16HBE14o-(46). A nine-amino-acid pIgR-binding peptide displayed by phages and camelid-derived heavy-chain-only antibodies (VHHs) were successfully transported across polarized pIgR-transfected MDCK cells (47, 48). Single-domain antibodies were also transcytosed across primary human tracheal bronchial epithelial cells in a human lung tissue model (40). While many of these studies demonstrated that monomeric binders to pIgRs, such as F_ab_ fragments, scFv fusion proteins, and VHHs, can undergo transcytosis, our monovalent anti-pIgR × cotinine bsAb was significantly less effective in transcytosis than the bivalent anti-pIgR x cotinine bsAb. (Fig. 3, Supplementary Figure 2b, and Supplementary Figure 11) (see the Supplementary Methods for detailed procedures). Notably, one study reported that the binding of dimeric IgA to pIgR induces dimerization and that this dimerization is necessary and sufficient to stimulate pIgR transcytosis (49).

*In vivo*, various studies have demonstrated the transcytosis capability of pIgR. A fusion protein consisting of an anti-SC scFv linked to A1AT was successfully transported across human tracheal xenografts, delivering anti-protease activity to the apical surface more effectively than passive diffusion (40). pIgR-binding peptides displayed by phages were detected in rat bile within 30 minutes of systemic injection (50). Additionally, an anti-*P. aeruginosa* IgG fused with a pIgR-binding peptide exhibited enhanced localization to bronchoalveolar spaces, retained Fc-mediated functionality, and significantly improved survival in an acute pneumonia model (51).

While these *in vitro* and *in vivo* studies have focused primarily on transporting therapeutic agents from systemic circulation to the bronchoalveolar space, our study aims to eliminate target molecules from systemic circulation through pIgR-mediated transcytosis into the intestinal lumen. This approach is particularly relevant given that IgA is the most abundantly produced immunoglobulin in mammals and is primarily secreted across mucosal membranes (52). IgA is produced at a rate of 66 mg/kg per day, surpassing all other immunoglobulin isotypes combined (53). Since a substantial amount of IgA is transported to the intestinal lumen via pIgR, it ranks as the second most prevalent antibody class in human serum (54).

We first confirmed *in vitro* that the anti-pIgR × cotinine bsAb could transport C-B-C from the basolateral chamber to the apical chamber through MDCK cells expressing pIgR, which was significantly different from the control bsAb (Fig. 3). However, it remained unclear whether the bsAb can transport a significant amount of cargo from the systemic circulation to the intestinal lumen in the presence of IgA and IgM. To confirm this, we injected 10 mg/kg of the C-B-C/anti-pIgR × cotinine bsAb complex into the systemic circulation of the mice. Both the total bsAb (bound or unbound to C-B-C) and the C-B-C/anti-pIgR × cotinine bsAb complex were rapidly cleared from the circulation, with plasma concentrations decreasing from 57 and 75 μg/mL at 0.5 hours to 10 and 11 μg/mL at 6 hours post-injection, showing a statistically significant reduction compared with that of the C-B-C/control bsAb complex (Fig. 4a,b).

We considered the possibility that C-B-C was released from the bsAb and subsequently excreted through the kidneys, but this was unlikely on the basis of previous and current observations. First, the *in vivo* half-life of the cotinine and anti-cotinine antibody complex was determined to be 8.3 hours (55). Furthermore, the concentrations of the C-B-C/anti-pIgR × cotinine bsAb complex and the anti-pIgR × cotinine bsAb remained similar (Fig. 4a,b,d), and the plasma concentration of unbound C-B-C was negligible (Fig. 4c,d), suggesting minimal dissociation of C-B-C from the bsAb. A notable amount (13.3% of the injected dose) of C-B-C was detected in the fecal material collected from both the small and large intestines of the mice injected with the C-B-C/anti-pIgR × cotinine bsAb complex, whereas no significant amount was detected in the C-B-C/control bsAb complex. It is currently unclear whether the bsAb undergoes transcytosis alongside IgA and IgM without competing for pIgR binding or if it effectively competes with IgA and IgM. The EC_50_ value of the bsAb for mouse pIgR was 0.23 nM, whereas the affinity constant (K_D_) for IgM and IgA binding to pIgR are 37 nM and 55 nM, respectively (56). This significant difference in affinity suggests that pIgR preferentially binds to bsAb over multimeric IgA and IgM, even under competitive binding conditions.

The average plasma volume of mice is 6.7 mL per 100 g of body weight (57). If the injected bsAb was evenly distributed in 20 g mice, the expected concentration would be approximately 140 μg/mL, which was observed in control bsAb-injected mice at 1 hour (Fig. 4b). However, the anti-pIgR × cotinine bsAb never reached this concentration and continuously declined from 30 minutes post-injection, remaining significantly lower than the control bsAb at all time points. This strongly suggests that clearance of the C-B-C/anti-pIgR × cotinine bsAb complex through the pIgR system occurs efficiently and rapidly, likely within 30 minutes of injection.

Although C-B-C was detected in fecal material from the small and large intestines of mice injected with the C-B-C/anti-pIgR × cotinine bsAb complex, it accounted for only 13.3% of the injected dose (Fig. 5). As the biodistribution analysis using ⁸⁹Zr-labeled anti-pIgR × cotinine bsAb and ⁸⁹Zr-labeled control bsAb showed no unexpected distribution patterns for the anti-pIgR × cotinine bsAb compared with the control bsAb and classical IgG molecules (Supplementary Figure 7) (32), the decline in the circulating C-B-C/anti-pIgR × cotinine bsAb complex is unlikely attributable to nonspecific tissue accumulation. As the *in vivo* half-life of the cotinine-anti-cotinine antibody complex is 8.3 hours, it is unlikely that the majority of C-B-C is dissociated from the bsAb and excreted through the kidneys. A more plausible explanation for the partial recovery of C-B-C from fecal material is that a major fraction of C-B-C is degraded by proteases originating from intestinal epithelial cells or the intestinal microbiome. In a previous study simulating intestinal fluid conditions, six out of fifteen peptides tested were rapidly degraded, with half-lives that were too short to be measured (58). It is also possible that some C-B-C underwent intracellular degradation within intestinal epithelial cells before reaching the lumen. Moreover, despite the high-density expression of pIgR on the intestinal epithelium, pIgR is also expressed on other mucosal epithelia (e.g., the stomach and lung). It is likely that the C-B-C/anti-pIgR × cotinine bsAb complex is transcytosed across these epithelia and is released into the stomach or lung lumen, where it may have been degraded by proteolytic enzymes.

To extend this approach to a physiologically relevant soluble target, we next evaluated the ability of anti-pIgR × complement C5 bsAb to deplete circulating complement C5 and assess its therapeutic impact in a DSS-induced colitis model. A single injection of anti-pIgR × complement C5 bsAb (10 mg/kg) significantly reduced plasma complement C5 levels for an extended duration (Fig. 6a), supporting its capacity for sustained systemic clearance.

Determination of the minimum effective dose is a key consideration in therapeutic development and depends on factors such as target abundance, production rate, half-life, and bsAb affinity. Consistent with this, dose–response analysis showed substantial depletion of circulating C5 across all tested doses (1, 2, and 5 mg/kg), with ≥90% reduction observed within 24 hours under the tested conditions (Fig. 6b). While lower doses (1 and 2 mg/kg) exhibited faster recovery, the higher dose (5 mg/kg) prolonged suppression, with reduced C5 levels persisting through 168 hours. Importantly, C5 concentrations remained below baseline at the final time point across all dose groups. These findings indicate that the durability of target depletion can be modulated in a dose-dependent manner. Because baseline plasma C5 concentrations in the lower-dose cohort were approximately 3.5-fold lower than those in the initial 10 mg/kg study, the effective bsAb:C5 ratio was likely higher in this experiment. Therefore, these data demonstrate that reduced bsAb doses can mediate substantial C5 depletion under the tested conditions but do not establish a minimum effective dose across a broader range of baseline C5 concentrations.

To evaluate whether this clearance translates into therapeutic benefit, we next assessed anti-pIgR × complement C5 bsAb in a DSS-induced colitis model. Therapeutic efficacy was evaluated at a dose (10 mg/kg) that provides sustained suppression of circulating C5 over the disease course. Compared with vehicle-treated mice, anti-pIgR × complement C5 bsAb significantly reduced the disease activity index (DAI), indicating a statistically significant effect (Fig. 7a). Even compared with the anti-complement C5 IgG-treated group, the therapeutic efficacy of the bsAb was greater, although the difference was not statistically significant.

Previous studies targeting complement C5 in inflammatory disease models have primarily focused on functional neutralization of circulating C5 and inhibition of downstream C5a and MAC formation (11). Multiple surrogate anti-mouse C5 antibodies, most prominently BB5.1 and 4G2, have been widely used to interrogate the role of terminal complement activation across diverse disease models. In many of these studies, sustained efficacy required relatively high systemic antibody exposure. For example, BB5.1 was administered at 37.5–50 mg/kg in models of collagen antibody-induced arthritis (16) and renal ischemia-reperfusion injury (11, 14), while repeated high-dose injections (40 mg/kg) were used in atherosclerosis (18, 19) and epidermolysis bullosa acquisita models (17). Similarly, in experimental autoimmune myasthenia gravis (EAMG) (20), the surrogate anti-C5 antibody 4G2 was administered at 40 mg/kg followed by maintenance dosing at 13 mg/kg to prevent neuromuscular junction injury. Prior colitis studies using anti-C5 reagents similarly relied on systemic administration at approximately 20–50 mg/kg and demonstrated reductions in weight loss, disease activity index, and histologic inflammation in both TNBS- and DSS-induced colitis models (12, 13, 15).

In contrast, our approach is mechanistically distinct from conventional target neutralization because it utilizes pIgR-mediated transcytosis to remove C5 from circulation rather than transiently suppressing its activity. Therapeutic efficacy in our DSS model was achieved under conditions where rapid and near-complete depletion of circulating C5 had already occurred, suggesting that this clearance-based mechanism may provide an alternative strategy to conventional complement blockade. Although a minimum effective dose was not formally established in this study, the substantial depletion observed with dose reduction suggests that therapeutic efficacy may be achievable without prolonged high-dose antibody exposure. In this context, estimated injection volumes for a 70 kg individual at 1–2 mg/kg would fall within a clinically feasible single-injection range, whereas higher doses could potentially be administered across multiple sites (59). Collectively, these findings support this removal-based strategy as a potential alternative to conventional complement blockade.

While these findings demonstrate the potential of this approach, additional questions remain to be addressed. It is unclear whether bi or multivalent binding of a bsAb to pIgR is essential for transcytosis. In our *in vitro* studies, where polymeric IgA and IgM were absent, the bivalent antibody format was required for more efficient transcytosis, which is consistent with a prior report (49). However, in *in vivo* settings, where polymeric IgA and IgM are naturally present, monovalent bsAb binding to pIgR may be transcytosed along with these endogenous ligands, provided that competition with endogenous ligands does not substantially impair transport efficiency. If this is the case, a broader range of bsAbs with diverse formats could be developed for the clearance of target molecules.

Our study establishes a strategy for eliminating circulating target molecules through direct transport, providing an alternative to conventional immune complex–mediated neutralization. This excretion-based approach enables rapid systemic clearance of target molecules through a non-hepatic and non-renal clearance mechanism and may provide a broadly applicable platform for the therapeutic regulation of circulating soluble targets.

## Method

### Cell culture

MDCK (NBL-2) and HEK293FT cells were obtained from the American Type Culture Collection (ATCC, USA). HEK293FT and MDCK cells were grown in Dulbecco’s modified Eagle’s medium (DMEM) (Welgene, South Korea) and minimal essential medium (MEM) (Welgene, South Korea), respectively, at 37°C in humidified air with 5% CO_2_. Both media were supplemented with 10% heat-inactivated fetal bovine serum (Gibco, Thermo Fisher Scientific, USA), 100 U/mL penicillin and 100 *μ*g/mL streptomycin. HEK293F cells (Invitrogen, USA) were cultured in FreeStyle^TM^ 293 Expression Medium (Gibco, Thermo Fisher Scientific, USA) supplemented with 100 U/mL penicillin and 100 *μ*g/mL streptomycin. The cells were grown at 37°C with 70% humidity and 5% CO_2_ in an orbital shaking incubator (Minitron, Switzerland).

### Generation of anti-pIgR antibodies

Five white leghorn chickens were immunized with recombinant human pIgR containing a histidine tag (2717-PG-050; R&D Systems, USA). For immunization and boosters, 5 *μ*g and 2.5 *μ*g of antigen, respectively, was used. Each injection was administered at two-week intervals, and 2 mL peripheral blood samples were collected one week after each injection for the titration of antibodies using ELISA and flow cytometry. The immunized chickens were sacrificed one week after the second booster, and their peripheral blood, spleen, bone marrow and bursa of Fabricius were collected for library construction as previously described (60).

Antibody library construction, biopanning and selection of positive clones were performed as described previously (60, 61). Briefly, total RNA was extracted from PBMCs, the spleen, the bone marrow, and the bursa of Fabricius using TRIzol® reagent (Invitrogen, USA) and used for cDNA synthesis with the SuperScript® III First-Strand Synthesis System (Invitrogen, USA). The gene fragments encoding the variable regions of the heavy and light chains of IgY were then amplified to construct a single-chain variable fragment (scFv)-display phage library. Libraries with complexities exceeding 10⁸ were generated and subjected to four rounds of biopanning against recombinant human pIgR immobilized on magnetic beads as described previously (62, 63). Following the final round of biopanning, scFv clones were randomly selected, individually cultured, and rescued for a phage enzyme immunoassay using microtiter plates (Corning, USA) coated with recombinant human pIgR as described previously (62–64). Positive clones were selected, and their nucleotide sequences were determined by Sanger sequencing (Macrogen, South Korea). Clone 1-1E was selected on the basis of its favorable properties for further development and was used in subsequent studies.

### Cloning and expression of the IgG and IgG-HC-scFv bsAbs

For the expression of IgG molecules, anti-pIgR IgG (clone 1-1E), anti-complement C5 IgG (36), and anti-cotinine IgG (27), the genes encoding the heavy chain (HC) and the light chain (LC) were subcloned and inserted into a mammalian expression vector as described previously (27). Briefly, the LC and HC sequences for each antibody were amplified by PCR using specific primers (Supplementary Table 1). In the case of the LC gene, *Age*I and *Xba*I restriction sites were incorporated at the 5′ and 3′ ends of the gene for cloning, respectively. For HC genes, *Nhe* I and *Bsi*WI restriction sites were added at the 5′ and 3′ ends, respectively. The amplified gene fragments were digested with the corresponding restriction enzymes and ligated into the expression vector.

The tetravalent IgG-HC-scFv bispecific antibodies (anti-pIgR × cotinine bsAb, anti-human EGFR × cotinine bsAb, and anti-pIgR × complement C5 bsAb) were prepared as described previously (28). Briefly, the genes encoding heavy chain and scFv fusion proteins were chemically synthesized with the sequence of the V_H_ domain, the CH_1_-hinge-CH_2_-CH_3_ regions of human IgG_1_, a (G_4_S)₃ flexible linker and the corresponding scFv fragment. The gene constructs were cloned into an expression vector through the *Nhe*I and *Bsi*WI restriction sites at the 5′ and 3′ ends, respectively.

The expression vectors were subsequently transfected into HEK293F cells (Invitrogen) using FectoPRO® (Polyplus-Transfections, France) following the protocol provided by the supplier. All proteins were purified from the culture supernatant using affinity chromatography (MabSelect^TM^, Cytiva, USA) according to the manufacturer’s protocol.

### Enzyme-linked immunosorbent assays (ELISAs)

To confirm the binding activity of the anti-pIgR × cotinine bsAb and control bsAb to human pIgR and cotinine, the wells of a 96-well microtiter plate (Corning, USA) were coated with 20 µL of recombinant human pIgR (2717-PG-050; R&D Systems, USA), recombinant mouse pIgR (2800-PG-050, R&D Systems, USA) or cotinine-conjugated bovine serum albumin (BSA) (Peptron Inc., South Korea) (5 µg/mL) overnight at 4°C. The wells were blocked with 3% (w/v) BSA in PBS for 1 hour at 37°C, followed by a 1-hour incubation at 37°C with serially diluted antibodies in 5-fold serial dilutions ranging from 1 μM to 0.02 pM. After washing with 0.05% (w/v) Tween 20 in PBS (PBST), the wells were probed with horseradish peroxidase (HRP)-conjugated anti-human IgG (Fc-specific) antibodies (1:4,000) (Sigma‒Aldrich, USA) for 1 hour at 37°C. The wells were then washed with 0.05% PBST, and 50 µL of 2,2’-azino-bis(3-ethylbenzothiazoline-6-sulfonic acid) (ABTS) substrate solution (Thermo Fisher Scientific, USA) was added to each well. The absorbance at 405 nm was measured with a Multiscan Ascent microplate reader (Labsystems, Finland). The control wells were coated with BSA to determine the background signal.

To test the simultaneous binding of the anti-pIgR × cotinine bsAb to human pIgR and cotinine, microtiter wells coated with 20 µL human pIgR (5 µg/mL) were incubated with the anti-pIgR × cotinine bsAb at 10 nM for 1 hour at 37°C. After washing with 0.05% (w/v) PBST, 10 nM C-B-C was added, and the mixture was incubated for 1 hour at 37°C. The wells were washed and probed with HRP-conjugated streptavidin (1:8,000) (Thermo Fisher Scientific, USA) for 1 hour at 37°C. After a final wash, ABTS substrate solution was added to each well, and the absorbance at 405 nm was measured.

For the quantification of the C-B-C/bsAb complex in the apical medium of the *in vitro* transcytosis assay or the plasma from the *in vivo* transcytosis assay, the microtiter wells were coated with 50 µL of streptavidin (Invitrogen, USA) at 5 µg/mL and blocked with 3% (w/v) BSA in PBS. The medium or the plasma was diluted to an appropriate concentration in blocking buffer, added to the wells, and incubated at 37°C for 2 hours. Following incubation, the wells were washed with 0.05% PBST and treated with an HRP-conjugated anti-human kappa light chain antibody (1:4,000) (Merck, Germany) for 1 hour at 37°C, followed by additional washes. ABTS substrate solution was then added to each well, and the absorbance was measured at 405 nm. The concentrations of the C–B–C/bsAb complex were determined by applying the absorbance value to the respective standard curve equations and calculating the corresponding concentrations.

To quantify IgG or bsAb antibodies in the *in vivo* transcytosis assay, appropriately diluted plasma was added to wells coated with 20 µL of goat anti-human Fc IgG antibodies (5 µg/mL) (Sigma‒Aldrich, USA) and incubated at 37°C for 1 hour. After the samples were washed with 0.05% PBST, an HRP-conjugated anti-human kappa light chain antibody (1:4,000) (Merck, USA) was added to the wells, and the samples were incubated for 1 hour at 37°C. The wells were washed and treated with ABTS substrate solution. Their concentrations were determined as described above using a standard curve.

To measure the concentration of free C-B-C in the plasma and the supernatant obtained from fecal sample processing, the appropriately diluted samples were added to microtiter wells coated with 50 µL of anti-cotinine scFv-human Fc fusion protein (Supplementary Figure 2c, Supplementary Methods) at 5 µg/mL for 2 hours at 37°C. After washing, the wells were treated with HRP-conjugated streptavidin (1:8,000) (Thermo Fisher Scientific, USA) for 1 hour. After the final wash, ABTS substrate solution was added to the wells. The concentrations were determined as described above using a standard curve.

Standard curves were generated using samples of known concentrations (Supplementary Figure 12). To quantify the C-B-C/bsAb complexes, preformed C-B-C/bsAb complexes at concentrations of 1, 5, 10, 20, 30, 40, and 50 nM were used. For free C-B-C, eight samples ranging from 1.28 pM to 100 nM were used. For bispecific antibody (bsAb) and IgG, twelve samples at concentrations ranging from 1.22 pM to 2.50 nM were used. For the antibodies and antibody complexes, the concentration ranges showing linear regression were selected for the determination of the sample concentration. The sample concentration was extrapolated from the absorbance readings that fell within the linear regression range of the standard curves. A standard curve for free C-B-C was generated using a four-parameter logistic (4PL) nonlinear regression model in GraphPad Prism v11.0 (GraphPad Software Inc., USA).

The binding activity of anti-pIgR × complement C5 bsAb and anti-complement C5 IgG to recombinant mouse pIgR and complement C5 was measured using microtiter plates coated with 20 µL of recombinant mouse complement C5 (CO5-H52Ha; Acro Biosystems, USA) (5 µg/mL) or recombinant mouse pIgR (2800-PG-050; R&D Systems, USA) (5 µg/mL). The wells were blocked with 3% (w/v) BSA in PBS for 1 hour at 37°C. The antibodies were added in 5-fold serial dilutions ranging from 0.02 pM to 1 μM for the complement C5-coated wells or at concentrations ranging from 2.56 pM to 1 μM for the pIgR-coated wells. After incubation for 1 hour at 37°C, the wells were washed with 0.05% (w/v) PBST. HRP-conjugated anti-human IgG (Fc-specific) antibody (1:4,000; Sigma‒Aldrich, USA) was added to the wells, which were subsequently incubated for 1 hour at 37°C. Following additional washes, 50 μL of ABTS substrate (Thermo Fisher Scientific, USA) was added, and the absorbance was measured at 405 nm.

### Synthesis of cotinine-biotin-cotinine (C-B-C)

Peptides were synthesized using Fmoc solid-phase peptide synthesis (Peptron Inc., South Korea). Trans-4′-cotininecarboxylic acid (Sigma‒Aldrich, USA) was conjugated to the free amine groups at the N-termini of the peptide linker sequence GGGGSKGGGGSK as well as to the ε-amino group of a C-terminal lysine. After Alloc deprotection of lysine within the peptide sequence using tetrakis(triphenylphosphine)palladium, biotin was conjugated to the free ε-amino group. For simplicity, cotinine-biotin-cotinine conjugates are referred to as C-B-C.

C-B-C was purified using reverse-phase high-performance liquid chromatography (RP-HPLC) with a C18 column. The purified compounds were subsequently analyzed and validated with mass spectrometry using an Agilent 1100 capillary liquid chromatograph and an HPLC system (Shimadzu Corp., Japan) equipped with a Capcell Pak C18 column (4.6 × 50 mm, 120 Å) (Shiseido, Japan).

### Generation of human pIgR-expressing MDCK cells

To construct a lentiviral vector encoding full-length human pIgR, a double-stranded gene fragment encoding full-length human pIgR was synthesized (IDT, South Korea) and subcloned and inserted into the pLenti6.3 plasmid (Invitrogen, USA), which was modified to include a puromycin resistance gene. One day prior to transfection, HEK293FT packaging cells were seeded at 2 × 10^6^ cells/mL on a 6-well tissue culture plate (Corning, USA) in lentiviral packaging medium composed of Opti-MEM I Reduced Serum Medium (Gibco, USA), GlutaMAX (Gibco, USA), 5% FBS (Gibco, USA), and sodium pyruvate (200 nM) (Gibco, USA). The pLenti6.3 plasmid encoding human pIgR and lentiviral packaging plasmids (psPAX2, and pMD2. G) were transfected into HEK293FT cells at a ratio of 4:3:2 using Lipofectamine 3000 (Thermo Fisher Scientific, USA) following the manufacturer’s protocol. The virus-containing culture supernatant was harvested after 48 hours, filtered through a 0.45 μm pore filter unit (Sartorius, Germany), and concentrated using Amicon® Ultra centrifugal filters (Merck, Germany).

MDCK (ATCC, USA) cells were seeded at 2 × 10^5^ cells/well in a 6-well culture plate (Corning, USA) one day before transduction. On the following day, the cells were transduced with a concentrated lentivirus containing the full-length human pIgR gene in the presence of polybrene (8 μg/mL). At 24 hours post transduction, the culture medium was replaced with fresh DMEM supplemented with 10% heat-inactivated fetal bovine serum (Gibco, Thermo Fisher Scientific, USA), 100 U/mL penicillin and 100 *μ*g/mL streptomycin. After an additional 36 hours, the cells were expanded to a 60 mm dish for selection with puromycin (2 μg/mL). The resulting MDCK-hpIgR cell pool was used for further studies.

### Flow cytometry

MDCK-hpIgR cells (5 × 10^5^) were seeded on 96-well V-bottom plates (Corning, USA) and treated with anti-pIgR × cotinine bsAb, anti-pIgR IgG, anti-cotinine IgG (Supplementary Figure 2d) or negative control IgG (palivizumab) (100 nM) that had been incubated either with (100 nM) or without C-B-C in 1% (w/v) BSA in PBS with 0.02% sodium azide (flow cytometry buffer) for 1 hour at 4°C. After a 1-hour incubation at 4°C, the cells were washed with flow cytometry buffer and incubated with a FITC-conjugated anti-human Fc antibody (1:100) (Thermo Fisher Scientific, USA) or APC-conjugated streptavidin (1:100) (BD Biosciences) for 50 minutes at 4°C. After a brief wash with flow cytometry buffer, the cells were resuspended in 150 μL of the buffer and analyzed by flow cytometry using a FACS Canto II instrument (BD Biosciences, USA). For each analysis, 10,000 cells were counted, and the data were analyzed using FlowJo software (TreeStar, USA).

### *In vitro* transcytosis assay

MDCK and MDCK-hpIgR cells were seeded onto polyethylene terephthalate (PET) membrane-permeable supports (diameter of 6.5 mm, pore size of 0.4 µm) (Corning, USA) at a density of 10^5^ cells/well in minimal essential medium (MEM) (Welgene, South Korea) and placed in a 24-well culture plate. The volume of medium in the basolateral and apical chambers was fixed at 500 µL and 150 µL, respectively. Separate wells of MDCK and MDCK-hpIgR cells were prepared for a lucifer yellow assay to assess tight junction formation.

After 48 hours, the permeable supports were gently washed with PBS to remove any dead cells. The basolateral medium was replaced with 500 μL of fresh medium, and the apical medium was replaced with 100 μL of medium containing 40 μM Lucifer yellow dye (Invitrogen, USA). The wells were covered to protect them from light and placed in a rocker for 60 minutes. Then, the apical and basolateral media were sampled, diluted ten-fold, and measured for fluorescence using a microplate reader (excitation: 428 nm, emission: 536 nm). The concentration of the lucifer yellow dye in each medium was calculated as described previously (31). MDCK monolayers with P_app_ ≤ 1 × 10⁻⁶ cm/s were considered to have formed tight junctions, as reported previously (48).

After confirming tight junction formation, the permeable supports were gently washed with PBS to remove any debris. The basolateral medium was replaced with 500 μL of fresh medium containing 600 nM C-B-C and 600 nM of either anti-pIgR × cotinine bsAb or control bsAb. The apical medium was replaced with 150 μL of fresh medium. After 12 or 24 hours, the apical medium was retrieved from the respective wells and subjected to ELISA for the quantification of C-B-C/bsAb complexes.

### *In vivo* transcytosis assay

Eight-week-old male C57BL/6 mice (JABIO, South Korea) were used for the experiment. Before injection, either the anti-pIgR × cotinine bsAb or the control bsAb was incubated with an equimolar amount of C-B-C for 30 minutes at 37°C to form C-B-C/bsAb complexes. The mice were injected with either the C-B-C/anti-pIgR × cotinine bsAb complex or the C-B-C/control bsAb complex (10 mg/kg) via the tail vein using a 26 G syringe and sacrificed after 0.5, 1, 3, and 6 hours (n = 3 per group). Blood was drawn from the central aorta and kept on ice for 1 hour in EDTA-treated tubes. After centrifugation for 15 minutes at 1500 × g, the plasma was collected for ELISA. After blood collection, the small and large intestines were excised. The luminal contents from each organ were collected with forceps, placed in 1.5 mL microcentrifuge tubes and stored at -80 °C overnight. The frozen fecal samples were then lyophilized for 48 hours.

### Fecal sample processing

Lyophilized fecal samples were weighed prior to resuspension in PBS. PBS was added to the fecal mass at a ratio of 100 μL per 100 mg to prepare a fecal suspension. The suspension was vortexed vigorously and incubated at room temperature for 2 hours. The samples were then centrifuged at 14,000 rpm for 30 minutes, and the supernatant was retrieved. To release the C-B-C bound to the antibodies, the supernatant was heated gradually from 40°C to 90°C (in increments of 5°C every 3 minutes) and incubated for 10 minutes at 90°C. The heated sample was centrifuged at 14,000 rpm for 30 minutes. The supernatant was subjected to ELISA for the quantification of C-B-C. The absorbance values were compared against a standard curve to calculate the amount of C-B-C.

### Administration of anti-pIgR × complement C5 bsAb to mice

Eight-week-old C57BL/6 mice (JABIO, South Korea) were injected with anti-pIgR × complement C5 bsAb, anti-complement C5 IgG, or PBS (vehicle) at 10 mg/kg via the tail vein (n = 3 per group). The mice were sacrificed 0.5, 2, 6, 24, 48, 72, 120 and 168 hours after the injection, and blood was collected in EDTA-treated tubes and left on ice for 1 hour. After centrifugation for 15 minutes at 1500 × g, the plasma was collected. The plasma concentration of complement C5 was measured using a mouse complement C5 quantification kit (ab264609; Abcam, UK) according to the manufacturer’s protocol. For dose-dependency studies, mice were administered anti-pIgR × C5 bsAb at 1, 2, and 5mg/kg, with all other experimental conditions identical to those described above.

### Induction of dextran sulfate sodium (DSS)-induced colitis in mice

Nine-week-old male C57BL/6 mice (JABIO, South Korea) were placed in cages equipped with 2.5% dextran sulfate sodium (DSS) (molecular weight 5,000) (MP Biomedicals, USA) in the drinking water (6 mL/mouse/day). The mice were intravenously injected with anti-pIgR × complement C5 bsAb or anti-complement C5 IgG at 10 mg/kg (n = 6 per group) or vehicle on days 0 and 2 from the initiation of DSS intake.

The severity of DSS-induced colitis was evaluated on day 7 after the initiation of DSS intake. The criteria included weight loss, stool consistency and the presence of blood, each scored on a scale of 0 to 4 according to a standardized classification (65). The disease activity index (DAI) was calculated by averaging the scores of these three parameters.

After the assessment, the mice were sacrificed, and blood was collected in EDTA-treated tubes and kept on ice for 1 hour. After centrifugation for 15 minutes at 1500 × g, the plasma was collected. The plasma concentration of complement C5 was measured using a mouse complement C5 quantification kit (ab264609; Abcam, UK) according to the manufacturer’s protocol. The plasma concentrations of IgG or bsAb antibodies were measured using ELISA.

### Statistical analysis

Statistical analyses were performed using GraphPad Prism version 11.0 software (GraphPad Software Inc., USA). The results are presented as the mean <u>±</u> standard deviation (SD) for the indicated number of independent subjects. The statistical significance was determined by the Mann‒Whitney U test. p values < 0.05 were considered statistically significant.

## Acknowledgement

This work was supported by the National Research Foundation of Korea (NRF) grant funded by the Korean government (grant no. RS-2025-02215541).

## Author contributions

J. Chae, H.K., S.Y.K. and J. Chung conceived and designed the project. J. Chae, S.H., N.S., J.W.A., E.S. and S.Y.K. performed the experiments, with S.J.L. responsible for radioisotope conjugation and J.H.C. for PET imaging. J. Chae and S.Y.K. analyzed the data. J. Chae and J. Chung wrote the manuscript, and S.Y.K. and J. Chung supervised the work.

