## Supplementary Information (SI) for "Polymeric immunoglobulin receptor (pIgR)-driven transcytosis clears target antigens from systemic circulation via a bispecific antibody"

#### Table of Contents


Fig. SI1: Purification and bio-layer interferometry assays of anti-pIgR IgG (Clone 1-1E).

Fig. SI2: SDS-PAGE analysis of antibodies

Fig. SI3: Flow cytometry analysis of MDCK-hpIgR cells

Fig. SI4: Lucifer yellow (LY) assay for evaluating the permeability of MDCK-hpIgR cell monolayer.

Fig. SI5: *In vitro* transcytosis assay.

Fig. SI6: ELISA configurations to determine the plasma concentration of C–B–C/bsAb complex, total bsAb, and free C–B–C

Fig. SI7: Biodistribution of $^{89}Zr$-labeled anti-pIgR × cotinine bsAb and control bsAb.

Fig. SI8: Heat treatment-induced dissociation of C–B–C from C–B–C/bsAb complex.

Fig. SI9: SDS-PAGE and ELISA of anti-pIgR × complement C5 bsAb and anti-complement C5 IgG.

Fig. S10: Evaluation of anti-pIgR × complement C5 bsAb interference with mouse complement C5 ELISA

Fig. SI11: Transcytosis of monovalent bispecific anti-pIgR × anti-cotinine antibody.

Fig. SI12: Standard curves for the quantification of bsAb, IgG, C-B-C/bsAb complex, and C-B-C.

Table SI1: Primer sequences used for PCR amplification of IgG- and bsAb-encoding genes.

Supplementary Methods: Biolayer interferometry assay, Expression and purification of anti-cotinine scFv-human Fc and anti-pIgR scFv-Cκ-anti-cotinine scFv recombinant fusion proteins, In vitro transcytosis assay of the monovalent bispecific anti-pIgR × anti-cotinine antibody (anti-pIgR scFv–Cκ–anti-cotinine scFv fusion protein), Radioisotope conjugation and biodistribution

#### Supplementary Figures

**a)**

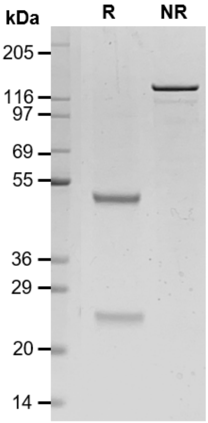


**b)**

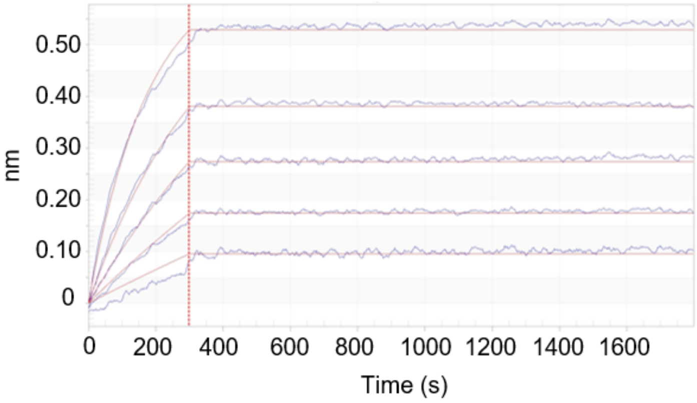


| $K_{on}$ (1/Ms) | $K_{dis}$ (1/s) | KD (M) | Full $R^2$ |
| --- | --- | --- | --- |
| $2.25 \times 10^{5}$ | $< 1.0 \times 10^{-7}$ | $< 1.0 \times 10^{-12}$ | 0.9971 |

**c)**

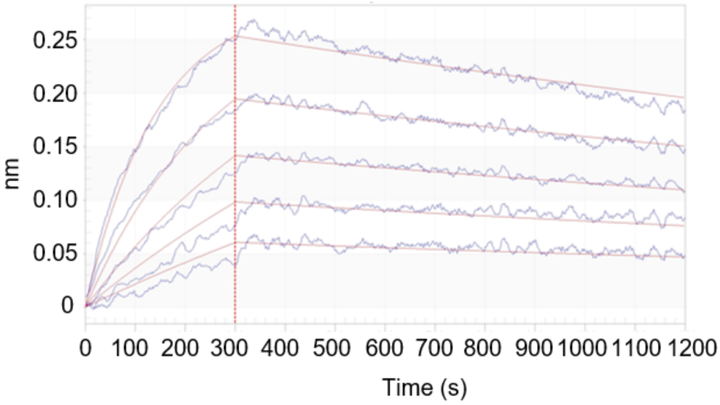


| $K_{on}$ (1/Ms) | $K_{dis}$ (1/s) | KD (M) | Full $R^2$ |
| --- | --- | --- | --- |
| $2.72×10^{5}$ | $2.86×10^{-4}$ | $< 1.05 ×10^{-9}$ | 0.9902 |

**Supplementary Figure 1. Purification and bio-layer interferometry assays of anti-pIgR IgG (Clone 1-1E).**

(a) Purified anti-pIgR IgG was resolved on 4-12% SDS-polyacrylamide gel and stained with Coomassie blue dye. Samples under reducing conditions (R) were prepared by adding lithium dodecyl sulfate (LDS) buffer and a reducing agent (dithiothreitol). Non-reducing samples (NR) were prepared without the reducing agent. (b) The anti-pIgR IgG was immobilized on a sensor chip, and binding to recombinant human pIgR (left) and mouse pIgR (right) was measured by bio-layer interferometry (Octet system, Sartorius). Binding kinetics were monitored in real time at multiple antigen concentrations.

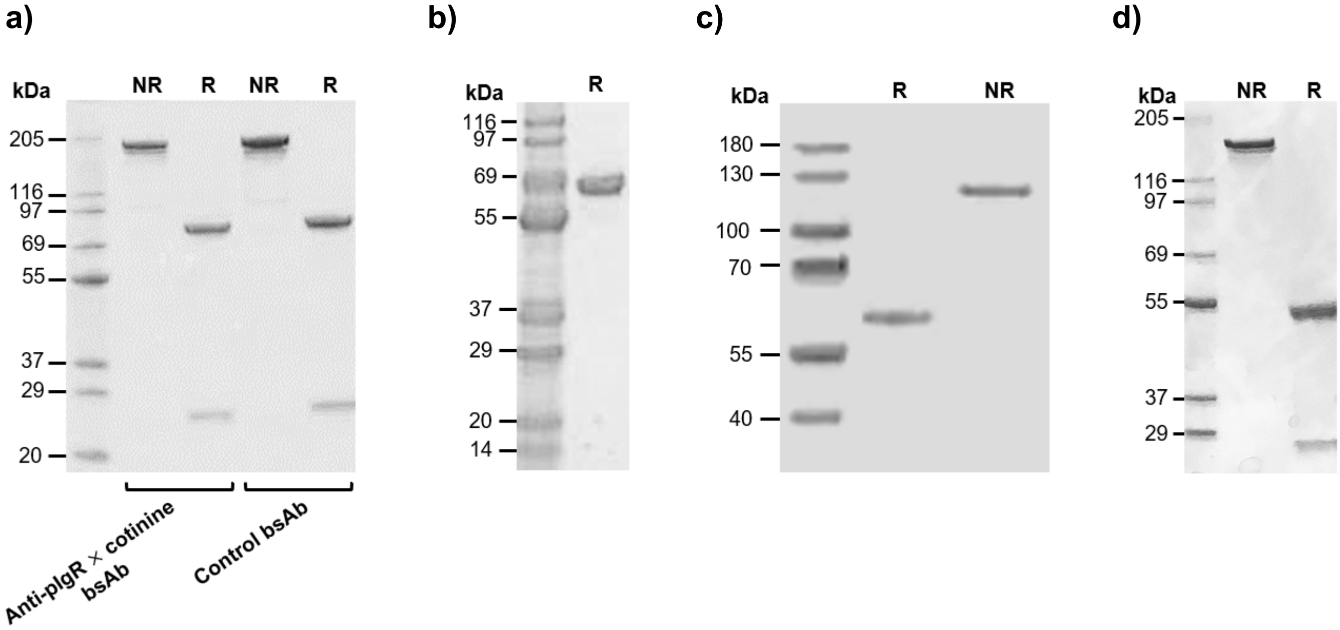


**Supplementary Figure 2. SDS-PAGE analysis of antibodies**

Purified anti-pIgR × cotinine bsAb and anti-EGFR × cotinine bsAb (control bsAb) antibodies (a), anti-pIgR scFv-human kappa light chain-anti-cotinine scFv recombinant fusion protein (b), bivalent anti-cotinine scFv-human Fc recombinant fusion protein (c), and anti-cotinine IgG antibody (d) were loaded onto a 4-12% SDS-PAGE gel. After gel electrophoresis, the protein bands were stained with Coomassie blue for visualization. Samples under reducing conditions (R) were prepared by adding lithium dodecyl sulfate (LDS) buffer and a reducing agent (dithiothreitol). Non-reducing samples (NR) were prepared without adding the reducing agent.

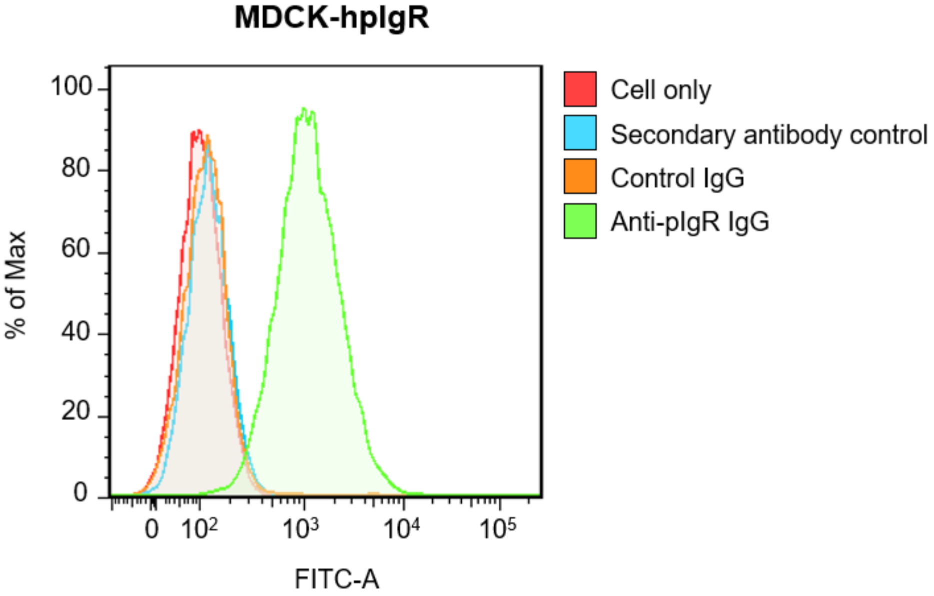


**Supplementary Figure 3. Flow cytometry analysis of MDCK-hpIgR cells**

MDCK cells were transduced with lentivirus with a gene encoding human pIgR. Cells were stained with anti-pIgR IgG or control IgG, followed by anti-human Fc antibody conjugated to FITC and analyzed by flow cytometry.

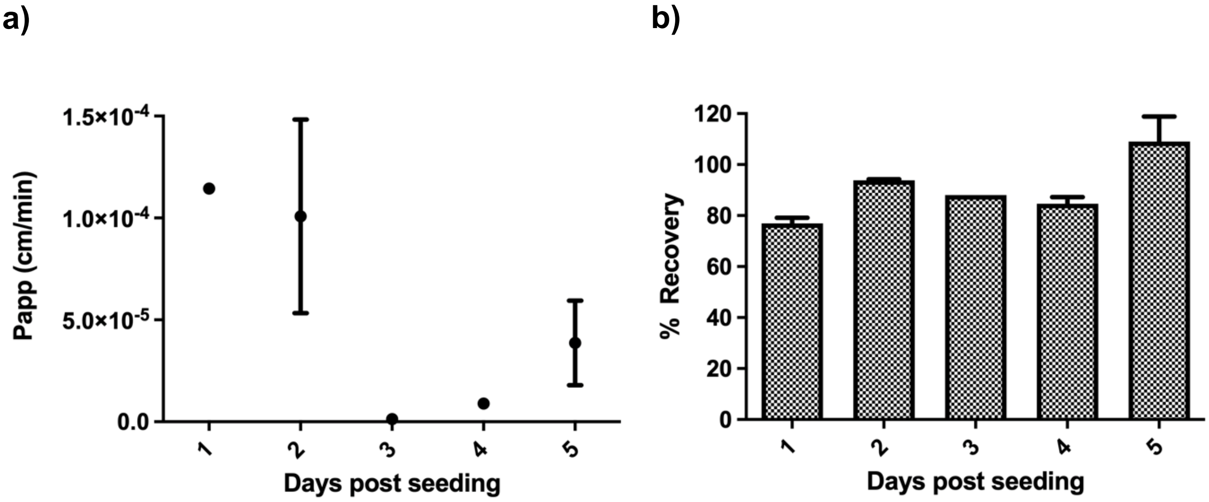


**Supplementary Figure 4. Lucifer yellow (LY) assay for evaluating the permeability of MDCK-hpIgR cell monolayer.**

(a) Apparent permeability of the MDCK-hpIgR cell monolayer was measured to confirm the formation of tight junctions. The basolateral medium was replaced with 500 μL of fresh medium, and the apical medium was replaced with 100 μL of medium containing 40 μM lucifer yellow dye (LY). After 1 hour on a rocker, the apical and basolateral media were measured for fluorescence using a microplate reader (Excitation: 428nm, Emission: 536nm). Then, the concentration of LY in each medium was calculated to determine apparent permeability ($P_{app}$). MDCK-hpIgR cell monolayers with $P_{app} < 1 \times 10^{-6}$ were considered to have formed tight junctions. (b) LY recovery was calculated as (final LY mass in apical chamber + final LY mass in basolateral chamber) / initial total LY mass

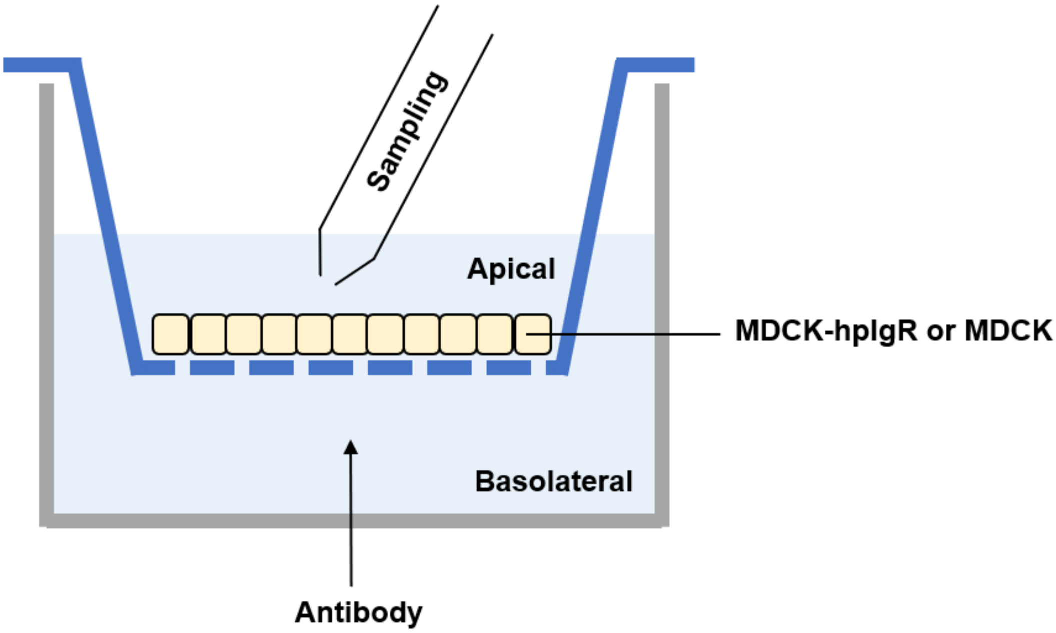


**Supplementary Figure 5. *In vitro* transcytosis assay.**

MDCK-hpIgR cells were seeded on permeable supports to form polarized monolayers. Anti-pIgR × cotinine bsAb or anti-EGFR × cotinine bsAb (control bsAb) was added to the basolateral chamber at 600 nM with equimolar C–B–C. Apical medium was collected after 12 and 24 hours, and the concentration of C–B–C/bsAb complex was measured. Non-transduced MDCK cells were used as a control.

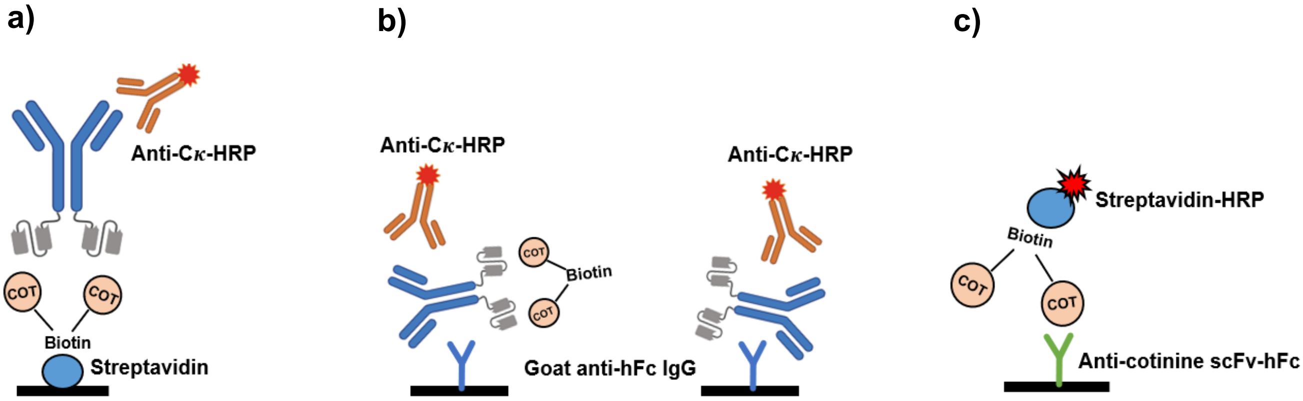


**Supplementary Figure 6. ELISA configurations to determine the plasma concentration of C–B–C/bsAb complex, total bsAb, and free C–B–C**

(a) Microtiter plates were coated with streptavidin and probed with HRP-conjugated goat anti-human kappa light chain antibody (anti-C$\kappa$-HRP) for the C–B–C/bsAb complex. (b) Plates were coated with goat anti-human Fc (hFc) IgG and probed with anti-C$\kappa$-HRP for bsAb. (c) Plates were coated with anti-cotinine scFv–human Fc (hFc) recombinant fusion protein and probed with HRP-conjugated streptavidin (Streptavidin-HRP) for free C–B–C.

**a)**

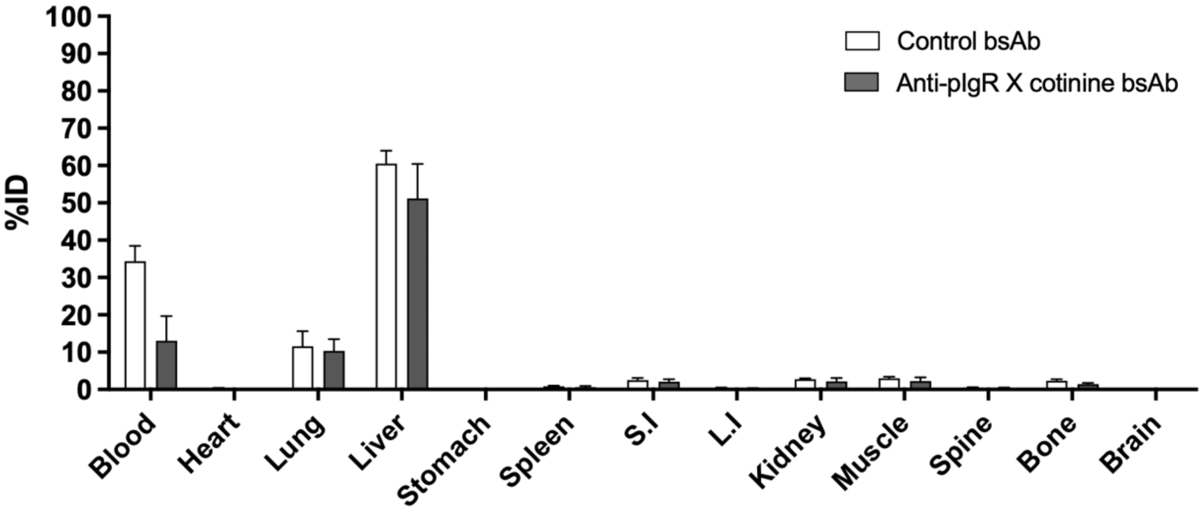

%ID
100
90
80
70
60
50
40
30
20
10
0
Control bsAb
Anti-pIgR X cotinine bsAb
Blood
Heart
Lung
Liver
Stomach
Spleen
S.I
L.I
Kidney
Muscle
Spine
Bone
Brain


**b)**

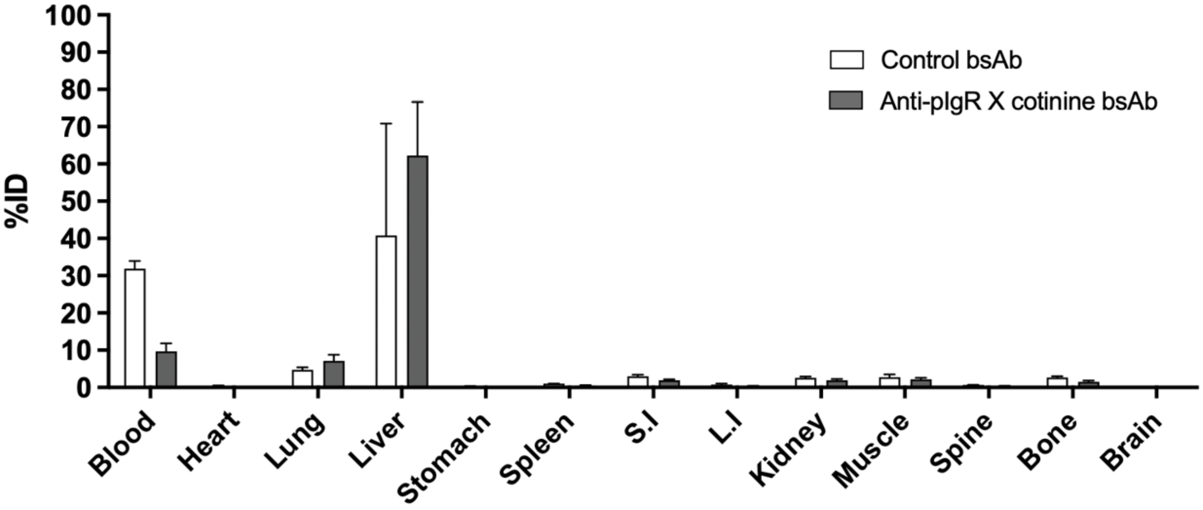

%ID
100
90
80
70
60
50
40
30
20
10
0
Control bsAb
Anti-pIgR X cotinine bsAb
Blood
Heart
Lung
Liver
Stomach
Spleen
S.I
L.I
Kidney
Muscle
Spine
Bone
Brain

**c)**

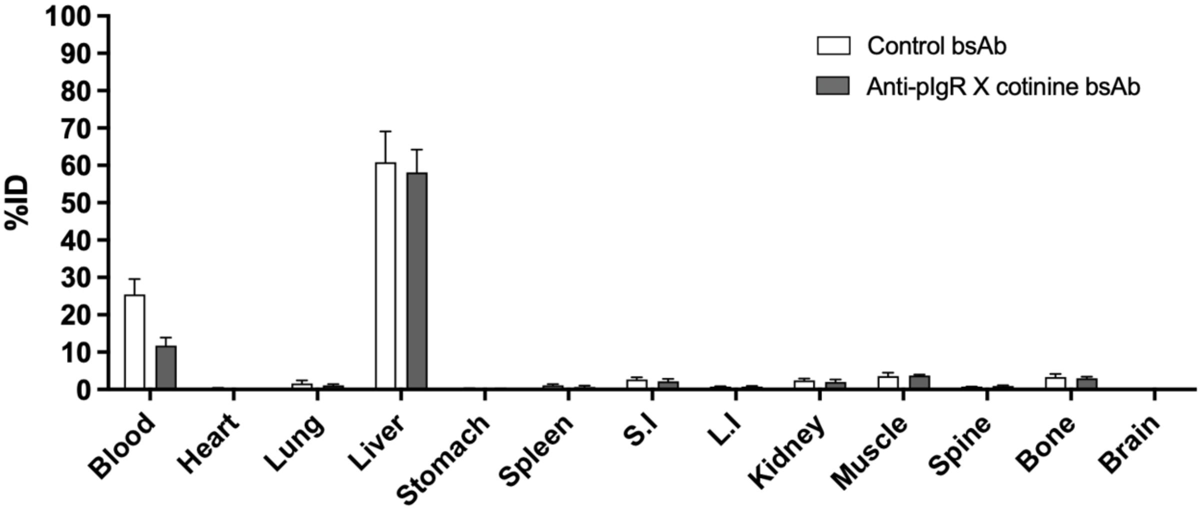

%ID
100
90
80
70
60
50
40
30
20
10
0
Control bsAb
Anti-pIgR X cotinine bsAb
Blood
Heart
Lung
Liver
Stomach
Spleen
S.I
L.I
Kidney
Muscle
Spine
Bone
Brain


**d)**

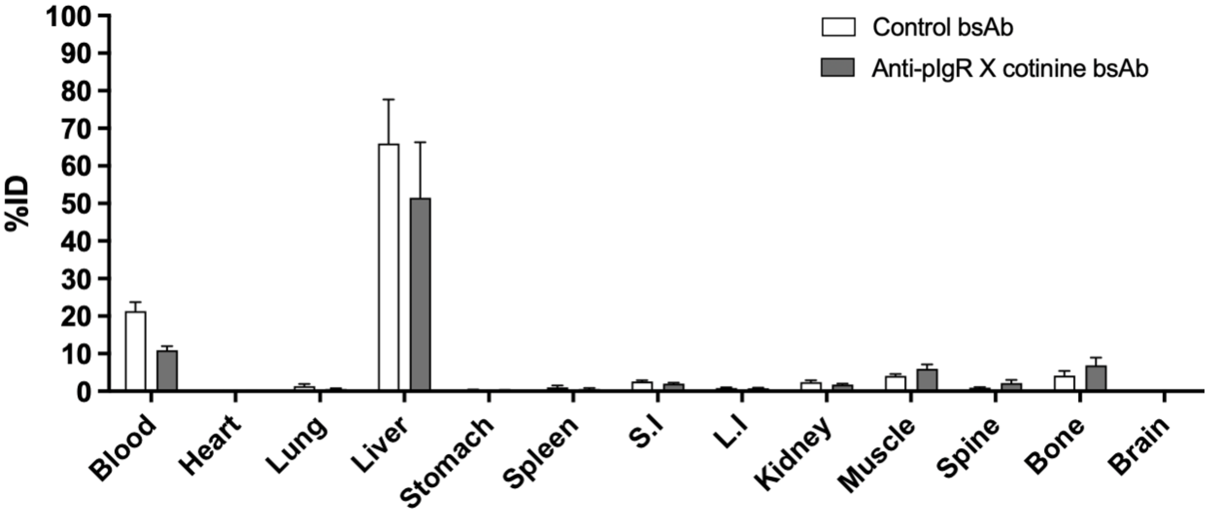

%ID
100
90
80
70
60
50
40
30
20
10
0
Control bsAb
Anti-pIgR X cotinine bsAb
Blood
Heart
Lung
Liver
Stomach
Spleen
S.I
L.I
Kidney
Muscle
Spine
Bone
Brain

**e)**

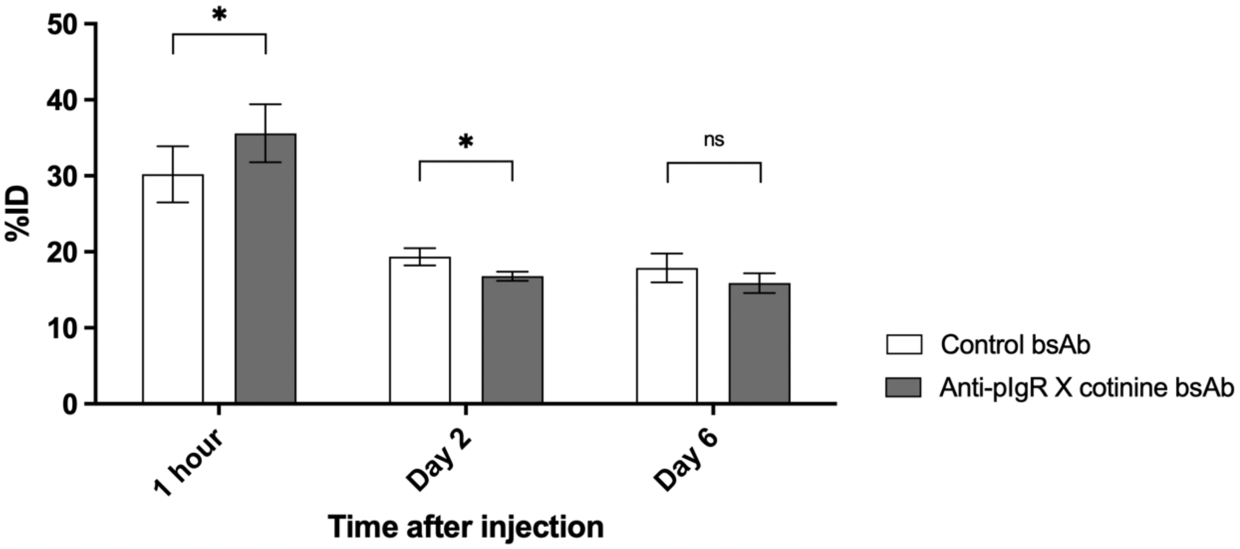


**Supplementary Figure 7. Biodistribution of $^{89}$Zr-labeled anti-pIgR × cotinine bsAb and control bsAb.**

Anti-pIgR × cotinine bsAb and control bsAb were conjugated with $^{89}$Zr and injected into C57BL/6 mice at 7.4 MBq (n = 6 per group). Biodistribution of $^{89}$Zr-labeled antibodies in various organs was determined at 0.5 hours (a), 1 hour (b), 3 hours (c) and 6 hours (d). Blood and major organs were harvested, and small tissue samples (or a small volume in the case of blood) were collected for radioactivity measurement using γ-counting. The percentage of injected dose (%ID) was calculated by multiplying the %ID per gram (%ID/g) by literature-reported average organ masses and blood volume for C57BL/6 mice. (e) The radioactivity of $^{89}$Zr-labeled antibodies in the liver at 1 hour, Day 2 and Day 3 was determined by PET imaging. Images were reconstructed using Tera-Tomo 3D software, and volumes of interest (VOIs) were manually drawn over the liver. To evaluate hepatic retention of the radiotracer at each time point, %ID was calculated directly from decay-corrected PET image data.

The %ID was calculated by normalizing the organ radioactivity to the total injected dose: %ID = (organ activity (Bq)/Injected activity (Bq)) × 100. *$p < 0.05$

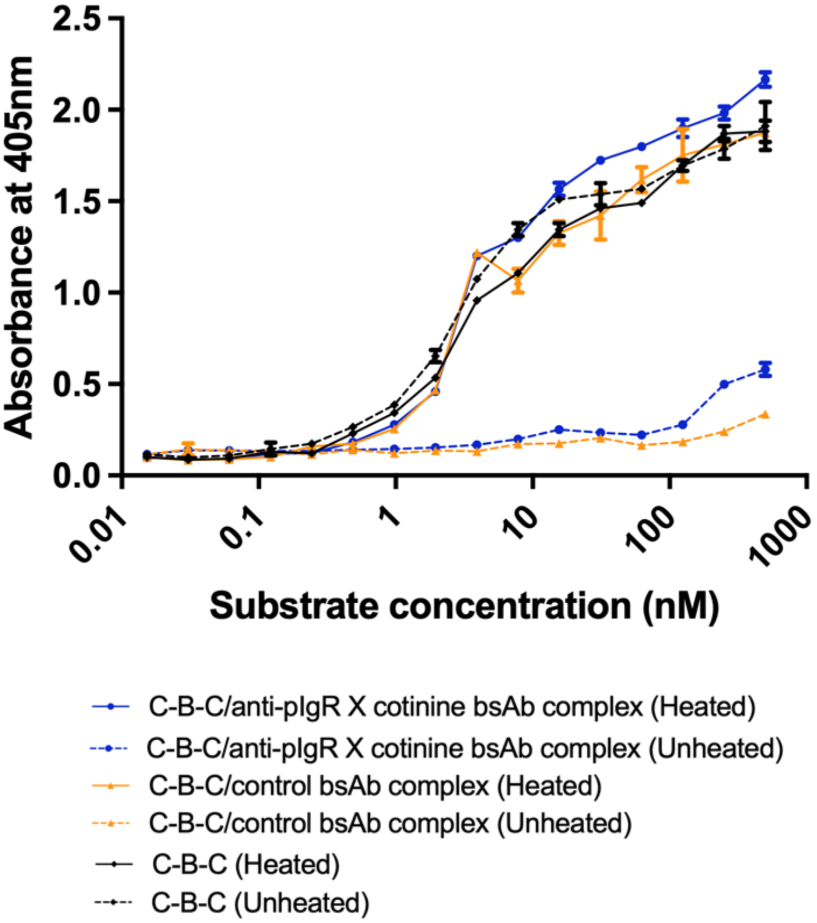


**Supplementary Figure 8. Heat treatment-induced dissociation of C–B–C from C–B–C/bsAb complex.**

Anti-pIgR × cotinine bsAb or anti-EGFR × cotinine bsAb (control bsAb) was incubated with C–B–C at an equimolar concentration (500 nM), and the complex was serially diluted twofold. The samples were either heated or left unheated, then centrifuged to remove aggregated proteins. Supernatants were collected and analyzed by ELISA to assess the relative recovery of free C–B–C.

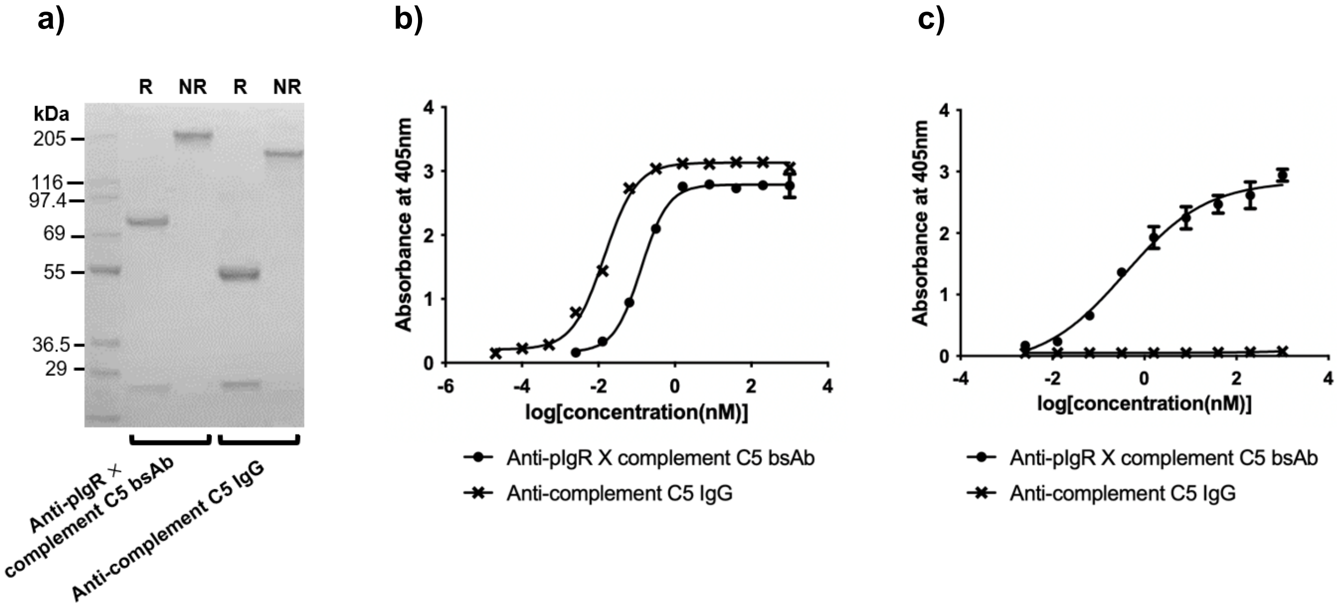


**Supplementary Figure 9. SDS-PAGE and ELISA of anti-pIgR × complement C5 bsAb and anti-complement C5 IgG.**

(a) Purified antibodies were resolved on a 4–12% SDS-PAGE gel under reducing (R) and non-reducing (NR) conditions and stained with Coomassie blue. Samples under reducing conditions (R) were prepared with lithium dodecyl sulfate (LDS) buffer and a reducing agent (dithiothreitol). Non-reducing samples (NR) were prepared without the reducing agent. (b–c) Antibodies were added to ELISA wells coated with mouse complement C5 (b) or mouse pIgR (c). After adding bsAb or IgG, the amount of bound antibodies was determined using HRP-conjugated anti-human Fc antibody and ABTS substrate solution. The absorbance was measured at 405 nm.

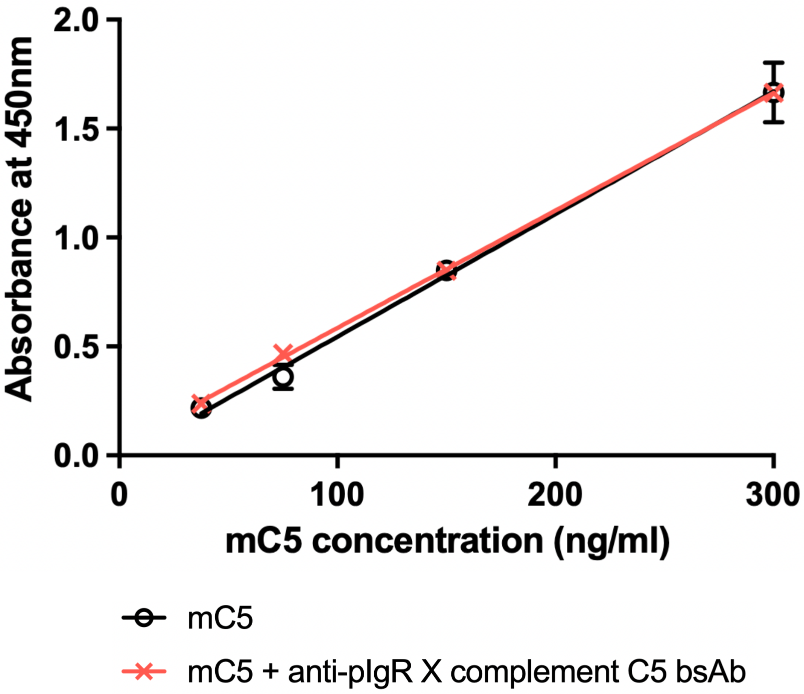


**Supplementary Figure 10. Evaluation of anti-pIgR × complement C5 bsAb interference with mouse complement C5 ELISA.**

Recombinant mouse complement C5 standards included with the commercial mouse C5 ELISA kit were used to assess whether anti-pIgR × complement C5 bsAb interfered with C5 quantification by competing for epitopes on the kit capture or detection antibodies. Standards were prepared at 300, 150, 75, and 32.5 ng/mL, either alone or with a 10-fold molar excess of anti-pIgR × complement C5 bsAb. ELISA measurements were performed in duplicate according to the manufacturer's protocol.

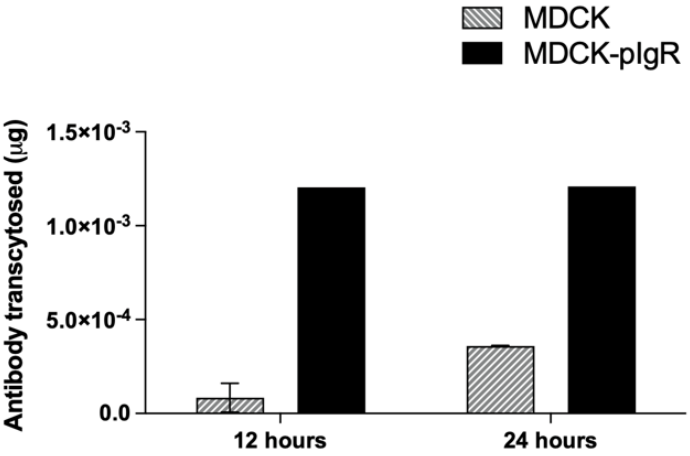



**Supplementary Figure 11. Transcytosis of monovalent bispecific anti-pIgR × anti-cotinine antibody.**

MDCK and MDCK-hpIgR cells were seeded on permeable supports. Monovalent bispecific anti-pIgR × anti-cotinine bsAb (anti-pIgR scFv–human kappa light chain–anti-cotinine scFv recombinant fusion protein) was added to the basolateral chamber. Apical medium was collected at 12 and 24 hours and analyzed by ELISA. In ELISA, microtiter plate wells were coated with cotinine-conjugated BSA and blocked. Then apical medium was added into wells and the amount of bound antibody was determined using HRP-conjugated anti-human kappa light chain antibody and ABTS substrate solution. Antibody concentration was determined using a standard curve. Data represent mean ± SD from duplicate experiments. The detailed procedures are described in Supplementary methods section.

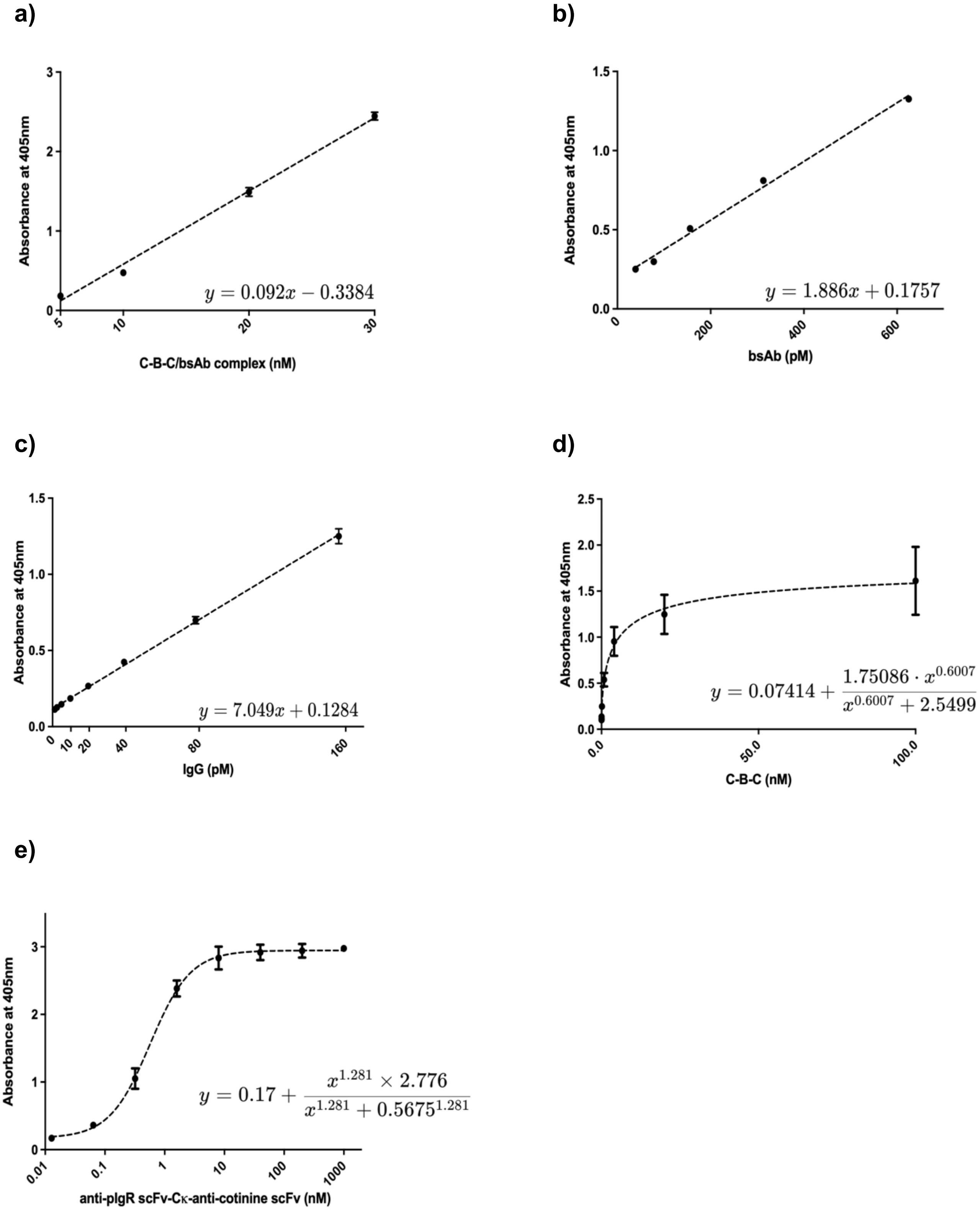

a)
Absorbance at 405nm
3
2
1
0
5
10
20
30
C-B-C/bsAb complex (nM)
$y = 0.092x - 0.3384$
b)
Absorbance at 405nm
1.5
1.0
0.5
0.0
0
200
400
600
bsAb (pM)
$y = 1.886x + 0.1757$
c)
Absorbance at 405nm
1.5
1.0
0.5
0.0
0
10
20
40
80
160
IgG (pM)
$y = 7.049x + 0.1284$
d)
Absorbance at 405nm
2.5
2.0
1.5
1.0
0.5
0.0
0.0
50.0
100.0
C-B-C (nM)
$y = 0.07414 + \frac{1.75086 \cdot x^{0.6007}}{x^{0.6007} + 2.5499}$
e)
Absorbance at 405nm
3
2
1
0
0.01
0.1
1
10
100
1000
anti-pIgR scFv-Cκ-anti-cotinine scFv (nM)
$y = 0.17 + \frac{x^{1.281} \times 2.776}{x^{1.281} + 0.5675^{1.281}}$

**Supplementary Figure 12. Standard curves for the quantification of bsAb, IgG, C-B-C/bsAb complex, and C-B-C.**

Standard curves were generated by ELISA. (a) Pre-formed C-B-C/bsAb complexes were added to streptavidin-coated wells and detected using HRP-conjugated anti-human kappa light chain antibodies. (b–c) Known concentrations of bivalent bispecific antibody (bsAb) (b) or IgG (c) were added to wells coated with goat anti-human Fc IgG antibodies and detected with HRP-conjugated anti-human kappa light chain antibodies. (d) Diluted C-B-C was added to wells coated with an anti-cotinine scFv-human Fc recombinant fusion protein and detected with HRP-conjugated streptavidin. (e) Monovalent bispecific anti-pIgR × anti-cotinine antibody (anti-pIgR scFv–Cκ–anti-cotinine scFv fusion protein) was diluted and added to wells coated with cotinine-conjugated BSA and detected with HRP-conjugated anti-human Kappa light chain antibody. Linear regression ranges used for quantification are indicated for bsAb/C-B-C complex, bsAb, and IgG. For free C-B-C and anti-pIgR scFv–Cκ–anti-cotinine scFv fusion protein, a standard curve was generated using a four-parameter logistic (4PL) sigmoidal non-linear regression model in GraphPad Prism version 11.0 software. Data represent mean ± SD from duplicate experiments.

| Antibody | Primer | Sequence (5’-3’) |
| --- | --- | --- |
| Anti-pIgR IgG | VL-F | CCCACCGGTCCGCCACCATGGGCTGGTCCTGCATCATCCTGTTCCTGGTGGCCACCGCCACCGGCCTGACTCAGCCGTCCTCGGTGT |
| | VL-R | GGGGCGGCCACGGTCCGTAGGACGGTCAGGGTTGTCCCG |
| | VH-F | CTAGCTAGCCGCCACCATGGGCTGGTCCTGCATCATCCTGTTCCTGGTGGCCACCGCCACCGGCGCCGTGACGTTGGACGAGTCCG |
| | VH-R | GAGGGGCCCTTGGTGGAGGCACTAGTGGAGGAGACGATGACTTCG |
| anti-complement C5 IgG | VL-F | CCCACCGGTCCGCCACCATGGGCTGGTCCTGCATCATCCTGTTCCTGGTGGCCACCGCCACCGGCGCCCTTACACAACCCTCTTCTGTA |
| | VL-R | GGGGCGGCCACGGTCCGCAATACAGTAAGAGTTGTACCAGCAC |
| | VH-F | CTAGCTAGCCGCCACCATGGGCTGGTCCTGCATCATCCTGTTCCTGGTGGCCACCGCCACCGGCGCTGTGACACTCGACGAGAGT |
| | VH-R | GAGGGGCCCTTGGTGGAGGCTGAGGATACTATGACCTCGGTACC |
| Anti-cotinine IgG | VL-F | CCCACCGGT CCGCCACCATGGGCTGGTCCTGCATCATCCTGTTCCTGGTGGCCACCGCCACCGGCGACATCCAGATGACACAGTCTCCATCTA |
| | VL-R | GGGGCGGCCACGGTCCGCTTAATTTCCACTTTGGTCCCCTGGC |
| | VH-F | CTAGCTAGCC GCCACCATGGGCTGGTCCTGCATCATCCTGTTCCTGGTGGCCACCGCCACCGGCAGGGAACACTGGTGACTGTCAGCTCC |
| | VH-R | GAGGGGCCCTTGGTGGAGGCGGAGCTGACAGTCACCAGTGTTCC |
| Anti-pIgR × cotinine bsAb | VL-F | GACACCGGTCCGCCACCATGGGATGGTCCTGTATTATTCTGTTCCTGGTCGCCACTGCTACTGGACTGACTCAGCCGTCCTCGG |
| | VL-R | AGAAGGCGCTGCAACGGTCCTTAGGACGGTCAGGGTTGTCCC |
| | VH-F | ACTGCTAGCCGCCACCATGGGCTGGTCCTGCATCATCCTGTTCCTGGTGGCCACCGCCACCGGCGCCGTGACGTTGGACGAGTC |
| | VH-R | TGGGTCCCTTGGTGCTGGCACTAGTGGAGGAGACGATGACTTCG |
| Anti-human EGFR × cotinine bsAb (Control bsAb) | VL-F | GACACCGGT CCGCCACCATGGGATGGTCCTGTATTATTCTGTTCCTGGTCGCCACTGCTACTGGA GATATTCTGCTGACTCAGAGCCCCG |
| | VL-R | AGAAGGCGCTGCAACGGTCCTTTTCAGCTCCAGCTTGGTCCCA |
| | VH-F | ACTGCTAGC CGCCACCATGGGCTGGTCCTGCATCATCCTGTTCCTGGTGGCCACCGCCACCGGC CAGGTGCAGCTGAAGCAGAGC |
| | VH-R | TGGGTCCCTTGGTGCTGGCGCTCACGGTGACCAGTGTGC |
| Anti-pIgR × complement C5 bsAb | VL-F | GACACCGGTCCGCCACCATGGGATGGTCCTGTATTATTCTGTTCCTGGTCGCCACTGCTACTGGACTGACTCAGCCGTCCTCGG |
| | VL-R | AGAAGGCGCTGCAACGGTCCTTAGGACGGTCAGGGTTGTCCC |
| | VH-F | ACTGCTAGCCGCCACCATGGGCTGGTCCTGCATCATCCTGTTCCTGGTGGCCACCGCCACCGGCGCCGTGACGTTGGACGAGTC |
| | VH-R | CTGATCAGCGGTTTGTACCGAGCTCCGTACGTCATGAGGATACTATGACCTCGGTACC |

**Supplementary Table 1. Primer sequences used for PCR amplification of IgG- and bsAb-encoding genes.**

Primers were designed to amplify the variable light chain ($V_L$) and variable heavy chain ($V_H$) regions for cloning into IgG or IgG-heavy chain–single-chain variable fragment (IgG-HC-scFv) expression vectors. ‘F’ and ‘R’ indicate forward and reverse primers, respectively.

### Supplementary Method

#### Biolayer interferometry assay

The affinity of the anti-pIgR IgG antibody for recombinant human and mouse pIgR was determined. Biolayer interferometry analysis was performed in black 96-well plates (Greiner, Austria) in a 200 μL sample or buffer per cell using Octet (Abclon, South Korea). Before each assay, AR2G biosensor tips (Sartorius, Germany) were prewetted in 200 μL of distilled water (DW) for at least 10 min. Subsequently, the purified antibody was diluted to 1 μg/mL in 10 mM sodium acetate, pH 6.0, and covalently immobilized onto the biosensor tips for 10 min by amine coupling. Unreacted active ester groups were blocked with 1 M ethanolamine, followed by an additional equilibration step for 300 seconds. Then, the association of the antibody with the antigen over a concentration range of 0 to 25 nM in 1× kinetic buffer was monitored. The association was monitored for 300 seconds at each concentration. Finally, the dissociation was observed in 1× kinetic buffer for 1,500 seconds. The association rate ($K_{on}$) and dissociation rate ($K_{off}$) were calculated by globally fitting the binding curves to a 1:1 binding model via Octet data analysis v9.0.0.10 software (Sartorius, Germany).

#### Expression and purification of anti-cotinine scFv-human Fc and anti-pIgR scFv-Cκ-anti-cotinine scFv recombinant fusion proteins.

To express the anti-cotinine scFv–human Fc recombinant fusion protein, a eukaryotic expression vector was prepared using pCEP4 plasmid (Invitrogen, USA) as described previously (1). The vector was designed to express the scFv–human $IgG_1$ Fc (hinge–$CH_2$–$CH_3$) fusion protein, where the gene encoding anti-cotinine scFv was inserted upstream of the gene encoding human $IgG_1$ Fc (hinge–$CH_2$–$CH_3$). Briefly, a gene encoding an anti-cotinine scFv was chemically synthesized with *Sfi*I restriction enzyme sites at both the 5′ and 3′ ends. Both the gene and the plasmid were digested with the *Sfi*I restriction enzyme and ligated.

To express the bispecific anti-pIgR scFv–Cκ–anti-cotinine scFv fusion protein, the pCEP4 vector system was used as described previously (1). Briefly, the anti-pIgR scFv and anti-cotinine scFv genes were digested with *Sfi*I and *Age*I/*Not*I, respectively, and cloned and inserted into a vector containing the gene encoding the human kappa light chain constant region (Cκ) between genes encoding the two scFvs. The C-terminal cysteine residue of Cκ was removed to prevent disulfide-linked dimerization.

All plasmid constructs were transiently transfected into HEK293F cells as described previously (2). The recombinant fusion proteins were purified from culture supernatants via affinity chromatography using MabSelect™ for anti-pIgR scFv-rabbit Fc and anti-cotinine scFv-human Fc or KappaSelect™ for anti-pIgR scFv-Cκ–anti-cotinine scFv according to the manufacturer’s protocol.

#### *In vitro* transcytosis assay of the monovalent bispecific anti-pIgR × anti-cotinine antibody (anti-pIgR scFv–Cκ–anti-cotinine scFv fusion protein).

MDCK and MDCK-hpIgR cells were seeded onto polyethylene terephthalate (PET) membrane permeable supports (diameter of 6.5 mm, pore size of 0.4 μm) (Corning, USA) at a density of $10^5$ cells/well in minimal essential medium (MEM) (Welgene, South Korea) and placed in a 24-well culture plate. The volume of medium in the basolateral and apical chambers was fixed at 500 μL and 150 μL, respectively.

After 48 hours, the permeable supports were gently washed with PBS to remove any dead cells.

The basolateral medium was replaced with 500 μL of fresh medium containing 600 nM anti-pIgR scFv–Cκ–anti-cotinine scFv fusion protein. The apical medium was replaced with 150 μL of fresh medium. After 12 or 24 hours, the apical medium was retrieved from the respective test wells and subjected to ELISA for the quantification of the antibody.

For the quantification of the anti-pIgR scFv–Cκ–anti-cotinine scFv fusion protein, the microtiter wells were coated with 50 μL of cotinine-conjugated bovine serum albumin (BSA) (Peptron Inc., South Korea) at 5 µg/mL and blocked with 3% (w/v) BSA in PBS. The apical medium was diluted to an appropriate concentration in blocking buffer, added to the wells, and incubated at 37°C for 2 hours. Following incubation, the wells were washed with 0.05% PBST and incubated with an HRP-conjugated anti-human kappa light chain antibody (1:4,000) (Merck, Germany) for 1 hour at 37°C, followed by additional washes. ABTS substrate solution was then added to each well, and the absorbance was measured at 405 nm. The concentrations of the antibodies were determined by applying the absorbance values to the respective standard curve equations and calculating the corresponding concentrations (Supplementary Figure 11e). The standard curve was generated using eight samples of known concentrations (12.8 pM to 1 μM) and fitted to a four-parameter logistic (4PL) sigmoidal nonlinear regression model in GraphPad Prism version 11.0 software (GraphPad Software Inc., USA).

#### Radioisotope conjugation and biodistribution

$^{89}ZrCl_4$ was prepared from $^{89}Zr$-oxalate (PerkinElmer). The $^{89}Zr$–DFO complex was generated by reacting 2.8 nmol of DFO with 62.9 ± 29.6 MBq of $^{89}ZrCl_4$ and subsequently conjugated to the anti-pIgR × cotinine bsAb and control bsAb following previously described protocols (3). Prior to injection, $^{89}Zr$-labeled anti-pIgR × cotinine bsAb and $^{89}Zr$-labeled control bsAb (each containing 7.4 MBq of radioactivity) were incubated with C-B-C at an equimolar ratio for 30 minutes at 37°C. The resulting complexes were injected intravenously into 8-week-old C57BL/6 mice (n = 6 per group) via the tail vein via a 26 G syringe.

To evaluate early biodistribution, the mice were sacrificed at 0.5, 1, 3, and 6 hours post-injection. Major organs and blood were harvested, and representative portions of tissue and blood were weighed and assessed for radioactivity using a γ-counter. All measurements were decay-corrected to the time of injection. The percentage of the injected dose per gram (%ID/g) was calculated by dividing the measured radioactivity in each organ by the total injected activity. Total organ %ID values were calculated on the basis of literature-reported mean organ masses and blood volume for C57BL/6 mice (https://www.taconic.com/resources/phenotypic-data/b6-physiological-data-summary).

For PET imaging, the mice (n = 6 per group) were anesthetized with 1.5% isoflurane in 100% $O_2$ and scanned at 1 hour, 2 days, and 6 days after the injection. Images were reconstructed via Tera-Tomo 3D software (Mediso, Hungary), and volumes of interest (VOIs) were manually drawn over the liver. Hepatic retention of the radiotracer at each time point was quantified by calculating the %ID directly from decay-corrected PET image data. The %ID was calculated by normalizing **the** organ activity to the total injected dose via the following formula: %ID = (organ activity (Bq)/injected activity (Bq)) × 100.
